# Thin2Seg: single-cell segmentation of label-free FLIM at low photon counts

**DOI:** 10.64898/2026.11.26.769454

**Authors:** Guangchen Wang, Matteo Nosè, Hang Zhou, Ruslan I. Dmitriev, Michael G. Monaghan, Mimi Zhang

## Abstract

**Significance:** Fluorescence lifetime imaging microscopy (FLIM) of NAD(P)H can spatially quantify and infer single-cell metabolism without labels. However, NAD(P)H’s weak autofluorescence requires prolonged acquisition times that risk phototoxicity and missing biological events, while shorter times acquire too few photons for current cell segmentation methods.

**Aim:** Thin2Seg is a framework for adapting a generalist segmentation network to meaningfully interpret low-photon FLIM micrographs using unlabeled recordings and a single annotated training image.

**Approach:** Binomial photon thinning was applied to generate low-photon views of full-photon FLIM recordings. A student network uses these low-photon views to predict the features that a teacher network extracts from the full-photon images. Thin2Seg was applied on subsets of polarized macrophages (MΦ, M1, M2a and M2c) and small intestinal organoid-derived FLIM datasets. It was compared with full-photon fine-tuning, photon augmentation, and segmentation after denoising. Per-cell lifetimes were estimated by pooling photons within predicted cell masks.

**Results:** Thin2Seg achieved the highest mean F1 scores among the methods tested on both datasets at median budgets of 1 and 0.5 photons per cell pixel. At 1 photon per cell pixel, Thin2Seg recovered 91% of annotated macrophages and estimated lifetimes within 10% of the full-photon reference for 51%. Median cell lifetimes were within 5% of the full-photon values in 95% of images, and M2a macrophages remained distinguishable from the other three polarization states.

**Conclusions:** Thin2Seg segments low-photon FLIM images directly from a single annotated training image, without a separate restoration step, enabling single-cell FLIM analysis from much shorter acquisitions.

## 1 Introduction

Fluorescence lifetime imaging microscopy (FLIM) quantifies the duration fluorophores remain in the excited state before emitting a photon. This lifetime is sensitive to the fluorophore’s molecular environment and is largely independent of fluorophore concentration and excitation power.^1, 2^ In biomedical research, label-free FLIM exploits this property by imaging and quantifying the metabolic coenzymes NAD(P)H, or reduced nicotinamide adenine dinucleotide (phosphate), and FAD, or flavin adenine dinucleotide. Both coenzymes are intrinsically autofluorescent and exhibit distinct lifetimes in their free and protein-bound states, allowing cellular metabolism to be studied non-invasively, without exogenous labels.^3, 4^ Over the past decade, label-free FLIM has become an established tool in biology, used to quantify metabolic states in live tissues,^5, 6^ classify immune cells,^7, 8^ and characterize organoids.^9, 10^

Studies such as these, investigate how metabolism differs between cells, which can only be discerned by resolving individual cellular dynamics. Averaging lifetime information over a field-of-view conceals cell-to-cell variation. Single-cell FLIM has emerged to define each individual cell as its own unit of analysis instead.^7, 11^ This, however, requires first delineating every cell by *cell segmentation*, and any segmentation errors propagate directly into the biological interpretation. A mask that captures only the nucleus, for instance, can yield a markedly different lifetime from one spanning both nucleus and cytoplasm. Single-cell FLIM is therefore only as reliable as its segmentation.

The very mechanism that makes label-free FLIM possible also makes cell segmentation difficult. Without exogenous stains, cells must be identified directly from autofluorescence intensity, whose contrast is governed by cellular metabolism rather than optimized to delineate cells by proxy of their containing cell border. Furthermore, NAD(P)H and FAD are inherently weak emitters compared with engineered fluorophores: free NAD(P)H, for example, has a fluorescence quantum yield of only about 2% (rising to 5%–33% when enzyme-bound), whereas engineered fluorophores such as rhodamine 6G and fluorescein can exceed 90%.^12^ Moreover, as NAD(P)H absorbs near 340 nm using standard laser illumination, where standard glass objectives transmit poorly, it is usually imaged by two-photon excitation between 720 and 760 nm (as in this work), while FAD is commonly imaged via single-photon confocal excitation at around 440 nm.^13^ Consequently, achieving adequate signal-to-noise ratio (SNR) in FLIM images requires long exposure times that risk phototoxicity and photodamage^14–16^ and preclude resolving biological processes faster than the acquisition itself.^11, 17^ In practice, acquisition times are therefore shortened as much as downstream analyses allow, meaning the usable photon budget is dictated by the minimum photon count that segmentation and lifetime extraction can tolerate.

Pretrained models such as Cellpose-SAM,^18^ StarDist^19^ and microSAM^20^ have become the default for cell segmentation with micrographs. However, these models are trained predominantly on high-SNR images of stained cells or on bright-field data. The conventional remedy for low SNR is to restore the image before segmenting it. The simplest form, spatial filtering or binning, suppresses noise at the cost of spatial resolution;^1, 21^ more sophisticated options include content-aware restoration networks^22^ and self-supervised denoisers such as Noise2Void and GAP.^23, 24^ Yet this denoise-then-segment approach has two limitations. First, the restoration process has a different objective than segmentation: a denoiser trained for pixel fidelity approximates the posterior mean of the clean image,^24^ which averages over plausible solutions and may blur boundaries between adjacent cells; better restoration therefore does not guarantee better segmentation.^25^ Second, errors introduced during restoration cannot be recovered downstream, as the segmenter sees only the denoiser’s estimate rather than the raw photon data. Several works have tried to close this gap. Joint networks train denoising and segmentation simultaneously,^26, 27^ but still rely on two distinct components. Cellpose-SAM adds shot noise during training, yet this augmentation is not matched to FLIM photon statistics, and its accuracy suffers at low photon counts.

Even so, an improved segmenter cannot recover every cell. Below a critical photon count, the boundary of a dim or crowded cell is difficult to discern by just the data, and any method may produce incorrect masks. Verifying mask accuracy against low-photon micrographs is difficult even for experienced assessors, so these errors often go undetected. Crucially, an incorrect mask can still yield a plausible-looking lifetime, leading to segmentation errors that silently bias single-cell readouts. Quality control therefore typically relies on manual inspection or ad hoc filters on mask size or model confidence, which do not scale to large datasets or quantify how many errors remain. Low-photon FLIM thus also requires a label-free step that decides, cell by cell, which masks can be trusted, with statistical control of the error rate among the cells that are kept.

In this study, we present Thin2Seg (Fig. 1), a semi-supervised approach that segments single cells directly from low-photon FLIM data. Instead of restoring the image and then segmenting it, Thin2Seg learns features that are insensitive to photon count. The whole network is trained end-to-end for segmentation, and it works on the raw photon data rather than on a denoiser’s estimate. Two lines of work motivate this design: perception trained end-to-end outperforms fixed processing pipelines,^28^ and teacher-student distillation, where one neural network learns to replicate the representations of a reference network, yields robust recognition under noise and low light.^29–31^ Accordingly, Thin2Seg combines two complementary training signals. The first is self-supervised and provides robustness to photon count: a student network receives photon-thinned copies of each unlabeled image, which simulate shorter acquisitions, and learns to predict the features that a slowly updated teacher extracts from the full-photon original.^32^ As this signal needs no annotations, it can draw on available unlabeled data. The second is supervised and provides the segmentation task itself: masks from a single annotated image are sufficient to train the segmentation head on top of these features. At inference, only the student is used, and it segments directly from low-photon data. Because thinning provides a full-photon reference for every unlabeled image, it also supplies the data needed to check segmentation without annotations. We use it to calibrate a label-free certification step: each predicted cell receives a conformal p-value, and cells are certified using a Benjamini-Hochberg procedure, so that the expected fraction of unstable masks among certified cells is held below a chosen level. A Learn-then-Test variant instead bounds this fraction within each acquisition. We evaluate Thin2Seg across photon counts, down to a median of 0.5 photons per cell pixel (ppp). As an application, we show that it enables segmentation-guided photon pooling^11^ from acquisitions at 1 ppp, recovering the lifetime of more cells than competing approaches.

**Fig 1.**
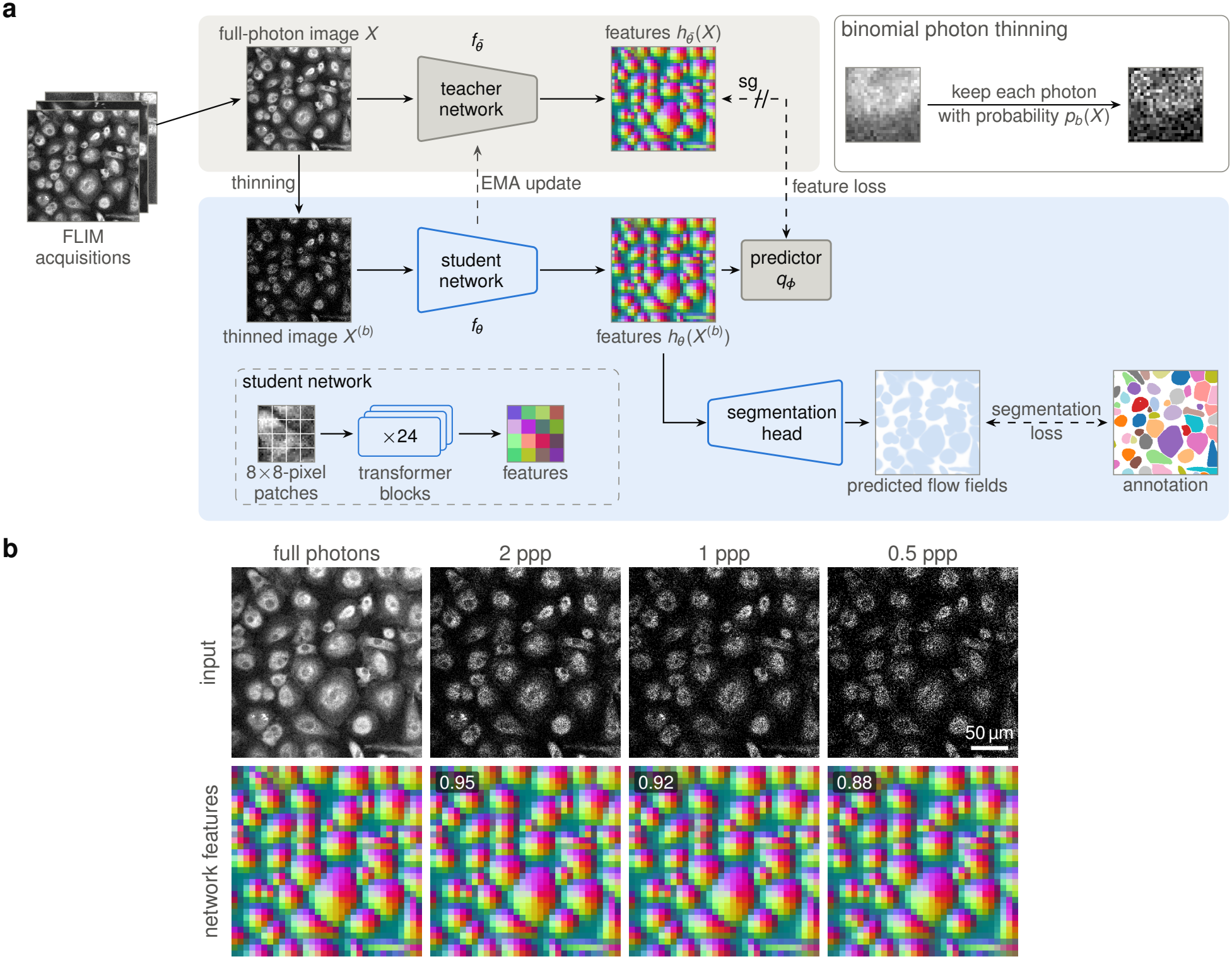
**Overview of Thin2Seg**. **(a)** Training scheme. We generate a spatially aligned, low-photon view of each unlabeled FLIM recording *X* by retaining each detected photon independently with probability *p_b_*(*X*). The student network receives the thinned images. The teacher network, whose weights are an exponential moving average (EMA) of the student’s, receives the original full-photon image. A predictor *q_ϕ_* maps the student’s features onto the teacher’s, and a feature loss between the two trains the student to encode, from the thinned image alone, enough information for the predictor to reproduce the teacher’s full-photon features. In parallel, a single annotated image supervises the segmentation head, which predicts flow fields and cell probability. Components in gray are used only during training. **(b)** Stability of the learned features across photon counts. Neck features of one macrophage field at full photons, 2, 1 and 0.5 ppp, represented as RGB color values. For every budget, the features are projected onto the first three principal components of the full-photon features, so the panels share one color scale. Numbers give mean cosine similarity to the full-photon features of annotated cells.

## 2 Materials and Methods

### 2.1 Datasets and annotation

#### Macrophages

Human monocyte-derived macrophages were obtained from whole blood donated with informed written consent (ethical approval: Faculty of Science, Technology, Engineering and Mathematics, Trinity College Dublin, reference 4878). Peripheral blood mononuclear cells were isolated by density gradient centrifugation (Lymphoprep^TM^, PROGEN) and matured into macrophages over 6 days in ultra-low attachment flasks in RPMI supplemented with 10% FBS, 1% penicillin/streptomycin and 50 ng/ml M-CSF. The purity of CD68+ macrophages was routinely above 95%, which was clarified by flow cytometry. Cells were seeded on glass-bottom dishes (150,000 cells per dish) and polarized for 48 hours with 50 ng/ml IFN-*γ* and 100 ng/ml LPS (M1), 20 ng/ml IL-4 and 20 ng/ml IL-13 (M2a), or 40 ng/ml IL-10 (M2c); unstimulated cells are denoted as MΦ. Cells from each donor were allocated into all four states, with three dishes per state and three to four fields of view imaged per dish. Two-photon FLIM was performed at 37 °C on a custom upright laser scanning microscope (Olympus BX61WI) with a titanium:sapphire laser (Chameleon Ultra, Coherent) operated at 80 MHz and a 25*×*/1.05 NA water-immersion objective. NAD(P)H was excited at 760 nm and its emission collected through a 480/64 nm bandpass filter with a hybrid photomultiplier detector (PMA Hybrid, PicoQuant) and a PicoHarp 300 TCSPC module (PicoQuant) in time-tagged mode. Each 512 *×* 512 image was acquired over 59 seconds (pixel dwell time 7.49 *µ*s; 5% laser power) and recorded as five frames of time-tagged photon counts with 4 ps time bins. The dataset consists of 186 images across five donors (34–42 per donor), of which 8 (two per polarization state) were annotated with reference to the intensity images and zero-shot Cellpose-SAM segmentations. The remaining unlabeled images were randomly partitioned into 45 training images and 133 calibration and test images.

#### Organoids

Small intestinal organoids derived from female Lgr5-GFP mice (*Mus musculus*; mSIO Lgr5GFP, originating from the duodenum and jejunum and expressing GFP in Lgr5-positive stem cells) were kindly provided by J. Puschhof and H. Clevers (Hubrecht Institute, Utrecht University, The Netherlands). As in a previous study,^33^ organoids were grown in Matrigel^TM^ domes in IntestiCult^TM^ organoid growth medium and passaged mechanically. Live organoids were imaged in glass-bottom chambers at 37 *^○^*C using an inverted STELLARIS 8 DIVE FALCON FLIM microscope (Leica Microsystems) equipped with a tunable infrared laser (Mai Tai HP, 690-1040 nm), operated at an 80 MHz repetition rate, and a temperature/CO_2_-controlled incubator (OKOLab). NAD(P)H FLIM recordings were acquired using HC PL APO 40 *× /*1.25 GLYC corr objective with 740 nm excitation and 410-470 nm emission and LAS X software 4.8.1. Data were exported as per-pixel decay histograms of 128 bins of 97 ps at 0.287 *µ*m per pixel. The dataset consists of 63 NAD(P)H images, each capturing one organoid. From these, 8 images were randomly selected and manually annotated using NR12S-stained membranes from a separate acquisition as a reference. The remaining unlabeled images were randomly partitioned into 27 training images and 28 calibration and test images.

Model performance is evaluated using eight training-evaluation splits per dataset, one for each annotated image. In each split, a different annotated image provides training supervision, and the remaining seven are held out for evaluation (Sec. 2.5).

### 2.2 Simulating short acquisitions by photon thinning

A FLIM acquisition is a photon-count array *X* = (*X*_u,k_), where *X*_u,k_ *∈* N is the number of photons detected in pixel *u ∈* Ω and time bin *k ∈ {*1*, . . . , K}*. The intensity image used as network input is the sum over time bins: 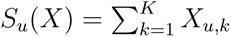

#### Thinning

Selecting a single frame or a subset of frames from a multi-frame FLIM recording yields data representing a shorter total acquisition time. However, the available durations depend on the number and duration of the recorded frames, which are set by the instrument, user, acquisition software, and imaging protocol. Binomial thinning allows finer control over the photon budget by retaining each detected photon independently with a chosen probability. It can be applied to both single- and multi-frame recordings. Specifically, if *X*_u,k_ *∼* Poisson(*µ*_u,k_),^34^ keeping each photon independently with probability *p ∈* (0, 1] gives^35^

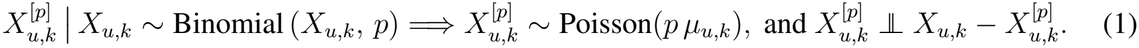

Every time bin of every pixel is thinned independently. Under the Poisson model, and assuming negligible detector dead time and pile-up, the thinned array has the same photon-count distribution as an acquisition lasting a fraction *p* of the original duration, while preserving the original pixel coordinates.

#### Photon budget

Photon level is expressed as a *photon budget b*, the median number of photons per cell pixel. For each image, a reference count is computed as *c*(*X*) = median_u_*_∈_*_F(X)_*S*_u_(*X*), where *F* (*X*) is the set of cell pixels: the annotated foreground where an annotation exists, and an Otsu-thresholded foreground otherwise. Thinning *X* to budget *b* uses retention probability 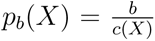 and *X*^(b)^ := *X*^[p_b_(X)]^ denotes the thinned copy, with *X*^(full)^ = *X*. All methods are evaluated on the same thinned copies of each image.

### 2.3 Thin2Seg

Thinning *X* to photon budget *b* yields a low-photon view *X*^(b)^ aligned with the full-photon image *X*. This alignment allows features from *X* to serve as training targets at corresponding locations in *X*^(b)^, even when the image is unlabeled.

Thin2Seg uses a pretrained Cellpose-SAM model as its student network *f*_θ_ (Fig. 1(a)). Given a thinned copy *X*^(b)^, the student takes its intensity image as input and produces a 256-channel spatial feature map *h*_θ_(*X*^(b)^) at the encoder neck. The segmentation head uses this feature map to predict cell flows and cell probability. During training, the same feature map also feeds a predictor *q*_ϕ_, conditioned on the photon budget *b* and the reference photon count *c*(*X*).

The teacher has the same architecture as the student, with parameters *θ̄* updated by an exponential moving average of *θ*. It takes the full-photon intensity image as input and produces the target feature map *h*_θ̄_(*X*). The student network and the predictor are trained to match the target features at corresponding spatial locations. In parallel, the single annotated image also provides segmentation supervision. At inference, only the student network *f*_θ_ is used.

#### 2.3.1 Training data

A training item is a pair (*X, b*) of an image *X* and a budget *b ∈ B*, with *B* = *{*full, 8, 4, 2, 1, 0.5*}* ppp, which covers moderate to extremely low photon counts. The unlabeled pool *U* is split randomly into two subsets: *U*_train_ is used for training, and *U*_cal_ is reserved for fitting, calibrating and testing quality control (Sec. 2.6). In each split, half of the training items are generated from a single annotated image and the other half from unlabeled images.

#### 2.3.2 Training objective

For an item (*X, b*), let ẑ = *q*_ϕ_ (*h*_θ_(*X*^(b)^); *b, c*(*X*)) and *ẑ* = sg [*h*_θ̂_(*X*)] be the predicted and target feature maps, where sg[*·*] is the stop-gradient operator. Let *z*^_v_*, ẑ*_v_ *∈* R^D^ be the *D*-channel feature vectors at location *v* of the feature map. The feature loss is defined as the mean squared normalized

Euclidean distance over all locations,

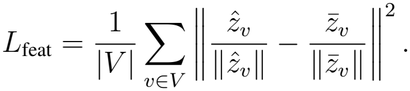

The total loss is

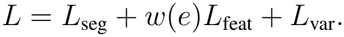

The coefficient *w*(*e*) weights the feature loss at epoch *e*. It rises linearly from 0 to 1 between epochs 10 and 20: *w*(*e*) = min *{*1, max *{*0, (*e −* 10)*/*10*}} .* For training items derived from the annotated image, *L*_seg_ combines the Cellpose flow and cell-probability losses. For training items from unlabeled images, *L*_seg_ = 0.

*L*_var_ is a variance floor on the student features *h*_θ_(*X*^(b)^), which keeps the features diverse and prevents representational collapse:^36^ 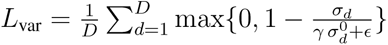 , where *σ_d_* is the standard deviation of channel *d* of *h*_θ_(*X*^(b)^) over feature-map locations, 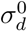 is the same quantity computed with the initial weights and averaged over training crops, and *ɛ* = 10*^−^*^6^. A channel is penalized when its spread falls below a fraction *γ* = 0.5 of its initial spread. The floor is applied to the student features *h*_θ_ rather than to the predictor output: the predictor could keep its outputs diverse while *h*_θ_ collapses, and since the predictor is discarded after training, *h*_θ_ must stay informative.

The parameters in the teacher network are updated after every step as *θ̄ ← η θ̄*+ (1 *−η*) *θ,* with momentum *η* increased from 0.99 to 0.999 over training.^32, 37^

#### 2.3.3 Optional pseudo-label supervision

In an optional variant, a separate, fine-tuned Cellpose-SAM model (herein termed the *labeling network*) predicts cell masks for each unlabeled full-photon image *X*. To assess mask reliability, the photons recorded in *X* are randomly partitioned into two disjoint sets, yielding complementary views *X*^[0.5]^ and *X − X*^[0.5]^. The labeling network segments each view independently. A cell is excluded from the segmentation loss if the corresponding masks in the two views have an IoU below 0.7 or if the cell fails the flow-error check. This check measures the mean squared difference between the predicted flow and the flow reconstructed from the mask, averaged over pixels within the mask.^38^ The retained full-photon masks serve as pseudo-labels for computing *L*_seg_ on all thinned copies of *X*. The EMA teacher extracts the target features for *L*_feat_ from the full-photon image *X*.

### 2.4 Implementation details

All segmentation networks (fine-tuned Cellpose-SAM, photon augmentation, Thin2Seg and its variants) are Cellpose-SAM^18^ initialized from the default weights and trained for 100 epochs of 31 steps at batch size 1 with AdamW (learning rate 10*^−^*^5^, weight decay 0.1). Zero-shot Cellpose-SAM, Cellpose3 restoration and cyto3 use their pretrained weights without further training. At each training step, one 256 *×* 256-pixel crop is randomly selected, and rotation and rescaling are applied as data augmentations. The network input is the intensity image *S*(*X*), rescaled between its 1st and 99th percentiles to suppress spurious bright spots. All models were implemented in PyTorch and trained on a single NVIDIA RTX 3060 (12 GB); training one model took about 30 minutes.

#### Fine-tuned and photon augmentation baselines

Thin2Seg was compared with fine-tuned Cellpose-SAM and photon augmentation. The fine-tuned baseline refines pretrained Cellpose-SAM model weights by training against the same annotated image used by Thin2Seg, at full photons, under the same optimization configuration and spatial augmentation. Photon augmentation follows the same procedure, but instead trains against thinned copies of the annotated image. It uses the same thinning budgets as Thin2Seg. Neither baseline uses unlabeled images. Both are trained using only the segmentation loss *L*_seg_ on the annotated image.

#### Denoise-then-segment baselines

Thin2Seg was also compared against denoise-then-segment pipelines built on two restoration models: GAP^24^ and Cellpose3 restoration.^39^ GAP was trained on all unlabeled images of each dataset using the default settings and applied to every evaluation acquisition. Cellpose3 restoration used the pretrained `denoise_cyto3` network (Cellpose 3.1.1.3) at the median annotated cell diameter of each dataset. The restored images from both methods were segmented by the split’s fine-tuned network. In addition, GAP restored images were segmented by zero-shot Cellpose-SAM and Cellpose3-restored images were segmented by the built-in `cyto3` model at the same diameter.

#### Thin2Seg variants

Thin2Seg was additionally compared with three training variants (Sec. 3.4). In the frozen-teacher variant, the fine-tuned Cellpose-SAM model for each split serves as the teacher, with its weights held fixed throughout training. The pseudo-label variant adds segmentation supervision from the masks predicted by the labeling network (Sec. 2.3.3); the manually annotated image is not oversampled in this variant. The Gaussian-noise variant tests whether training requires the exact photon statistics of binomial thinning or only their per-pixel mean and variance. Specifically, it generates low-photon copies at budget *b* by sampling from:

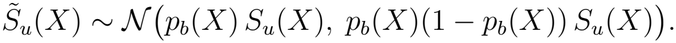

The resulting values are continuous and can be negative. This variant otherwise follows the standard Thin2Seg protocol for training settings, feature targets, and evaluation.

### 2.5 Evaluation and error decomposition

Evaluation follows the eight training-evaluation splits described in Sec. 2.1. Thin2Seg additionally uses the unlabeled training pool *U*_train_ (45 macrophage and 27 organoid images, one-fourth and one-half of the unlabeled images, respectively). Every test image is evaluated at budgets *b ∈ {*full, 2, 1, 0.5*}* ppp, with three independent thinning draws per budget shared by all methods. Metrics are computed per image and averaged over test images, thinning draws and training splits.

#### Segmentation metrics

Let *G* denote the set of annotated cell masks in a test image and *P*_b_ the set of masks predicted on the same image thinned to photon budget *b*. An annotated mask and a predicted mask are eligible for matching if their IoU is at least *t*. Because masks within each set are disjoint, matches are unique for *t >* 0.5. At *t* = 0.5, exact ties require a one-to-one assignment. At photon budget *b* and IoU threshold *t*, let *κ*_g_(*b*; *t*) = 1 if annotated cell *g* is matched to a predicted mask, and 0 otherwise. Each matched cell counts as one true positive. The F1 score is computed as

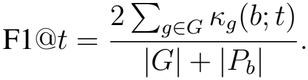

F1@0.5 and F1@0.75 are reported to assess segmentation performance under two overlap criteria.

For each annotated cell *g*, the area ratio is the area of the overlapping predicted mask with the highest IoU divided by the annotated cell area. If no predicted mask overlaps *g*, the area ratio is set to zero. A cell is classified as *shrunk or missed* if its area ratio is below 0.6, and as *recovered* if it is matched to a predicted mask at an IoU threshold of 0.5, i.e., *κ*_g_(*b*; 0.5) = 1. The two classes are not mutually exclusive, as a recovered cell can be classified as shrunk when its area ratio is between 0.5 and 0.6.

#### Model and photon-induced errors

Cell matches in each full-photon image are compared with those in its thinned copy at photon budget *b*. For both datasets, predicted masks are matched to annotated cells at an IoU threshold of *t* = 0.5, with *κ*_g_(*b*) := *κ*_g_(*b*; 0.5). *Model error* is defined as the fraction of annotated cells that are unmatched at full photon counts, and *rate lost* (i.e., photon-induced error) as the fraction of cells matched at full photon counts that become unmatched after thinning at budget *b*:

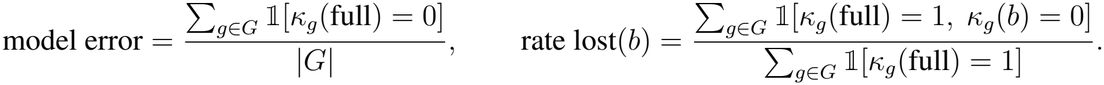

#### Cell-probability logit threshold

Cellpose-SAM considers a pixel for mask generation if its predicted cell-probability logit exceeds *λ*. Raising *λ* can shrink masks and exclude faint cells. Unless stated otherwise, masks for all evaluations are generated with the default threshold *λ* = 0, which corresponds to a sigmoid score of 0.5. To confirm that comparisons are not dominated by per-image bias in mask extent, Supplementary Tables S1 and S2 additionally report the evaluations at an F1-maximized threshold, chosen per test image from *λ ∈ {−*6*, . . . ,* 3*}* to maximize F1 at full photons, and shared across its thinned copies. This removes per-image bias but requires the test annotation, so it serves model comparison only.

#### Statistical tests

Methods are compared by pairing their scores on each held-out annotated image. Each image’s score is averaged over the thinning draws and over the training splits in which it is not used for training. Paired differences are tested with the two-sided exact Wilcoxon signed-rank test. Note that with 8 annotated images per dataset, the smallest attainable *p*-value is 0.008. No correction for multiple comparisons is applied, and Thin2Seg is considered better than an alternative when the comparison is significant on its own. Statistical test results are reported in Supplementary Tables S3-S4.

### 2.6 Label-free certification of cell masks

Certification decides whether masks predicted from a low-photon acquisition can be trusted without annotations. It uses full-photon recordings as the reference and tests whether a mask is stable under photon loss. Two certification procedures are evaluated under the same reliability score and data splits: conformal selection controls the expected fraction of unstable masks among all those certified; Learn-then-Test (LTT) bounds the fraction of unstable masks within each acquisition.

#### Stability labels and reliability score

For each image in the set of unlabeled images not used for training, *U*_cal_, the segmentation network predicts masks at photon budget *b* and at full photon counts. A mask *j* predicted at budget *b* is marked stable (*y*_j_ = 1) if its IoU with the corresponding full-photon mask is at least *t*. Otherwise, *y*_j_ = 0. A separate logistic regression model is fitted for each photon budget to predict mask stability from five features: flow error, cell-probability score, mask area, total photon count within the mask, and photons per pixel within the mask. The estimated probability that mask *j* is stable defines its reliability score *r*_j_.

#### Calibration data splits

*U*_cal_ is randomly split into three approximately equal parts, used for fitting the reliability score, calibration, and testing, respectively.

#### Conformal selection

Conformal selection controls the false discovery rate (FDR), i.e. the expected proportion of unstable masks among certified masks, at a target level *α*. Let *C* be the set of calibration cells. For each test mask *j*, a conformal selection *p*-value is computed for the null hypothesis that the mask is unstable (*H*_j_ : *y*_j_ = 0):

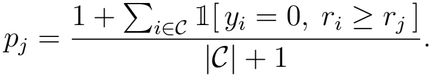

Given *m* test cells of one acquisition with ordered *p*-values *p*_(1)_ *≤ · · · ≤ p*_(m)_, the Benjamini-Hochberg procedure^40^ is applied at target level *α*. The *k*^*^ cells with the smallest *p*-values are certified, where *k*^*^ = max(*{*0*} ∪ {*1 *≤ k ≤ m* : *p*_(k)_ *≤* *kα*/*m*}). If *k*^*^ = 0, no cells are certified.

If the calibration and test cells are exchangeable, this procedure controls the FDR at level *α*.^41^

Since masks predicted within the same image may be dependent, the cell-level false discovery rate is assessed empirically on held-out images.

#### Learn-then-Test

The FDR is an average over acquisitions, so a single acquisition can contain a larger proportion of unstable masks. We therefore also calibrate a reliability-score threshold *ϑ* with Learn-then-Test (LTT),^42^ which certifies cells with *r*_j_ *≥ ϑ* and limits the probability that more than 15% of the certified masks in a new acquisition are unstable. For acquisition *A* and certification threshold *ϑ*, the false discovery proportion FDP(*A*; *ϑ*) is the proportion of certified masks that are unstable. LTT selects *ϑ̂* such that

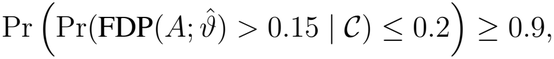

where the outer probability is over the calibration data. One thinned copy of every calibration image is generated at each photon budget. For each candidate threshold *ϑ*, the number of images with an FDP above 0.15 is recorded, and a one-sided binomial test is applied with a null exceedance probability of 0.20, treating the calibration acquisitions as independent.

#### Evaluation

We report the empirical FDR, computed as the mean FDP over test acquisitions, with an FDP of zero when no mask is certified. We also report *power*, computed as the fraction of stable masks that are certified. For LTT, we also report the fraction of test acquisitions with an FDP above 0.15. As a baseline, Cellpose’s flow error check is applied, which accepts masks with a flow error of at most 0.8. Two hundred random splits are generated with a fixed seed, with each image and all its thinned copies assigned to a single part within each split. Results are averaged across the 200 splits. For macrophages, certification is also tested on the first recorded frame of each recording, both thinned to 1 ppp and unthinned (3–8 ppp). Calibration always uses thinned full recordings, as it would in practice.

### 2.7 Segmentation-guided lifetime estimation

Following Samimi et al.,^11^ all photons inside a mask *M ⊂* Ω are pooled into one decay histogram, 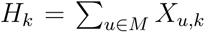 The histogram is fitted by Poisson maximum likelihood with the normalized two-component model

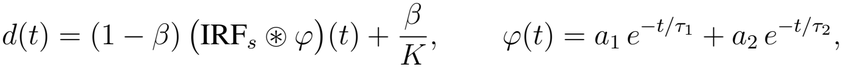

where IRF_s_(*t*) = IRF(*t − s*) is the instrument response function shifted by *s*, ⊛ is periodic convolution over the laser period, *β* is the fraction of constant background, *K* is the number of time bins, and *{a*_1_*, a*_2_*}* and *{τ*_1_*, τ*_2_*}* are the amplitudes and lifetimes of the components. The amplitude-weighted mean lifetime 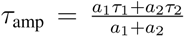 is reported. Per image median lifetimes are compared across the four macrophage states with a Kruskal-Wallis test, with each image treated as one observation. Supplementary Table S5 reports the overall test results and the Holm-adjusted *p*-values for the six pairwise Dunn tests.

## 3 Results

### 3.1 Effect of photon count on segmentation algorithms

The two datasets differ in both total photons collected and their spatial distribution within cells (Fig. 2(a–b)). At full acquisition duration, macrophage recordings have a median of 23 ppp (interquartile range 16–32), compared with 47 ppp (interquartile range 35–62) for organoids. Consequently, thinning to a given photon budget removes a larger fraction of signal from organoid images. Within individual cells, photon counts vary more strongly in macrophages than in organoids (median coefficient of variation 0.55 vs. 0.28). Macrophages are bright toward the center and dim at the periphery, whereas organoid cells are more uniformly bright, dimming only in the nucleus.

**Fig 2.**
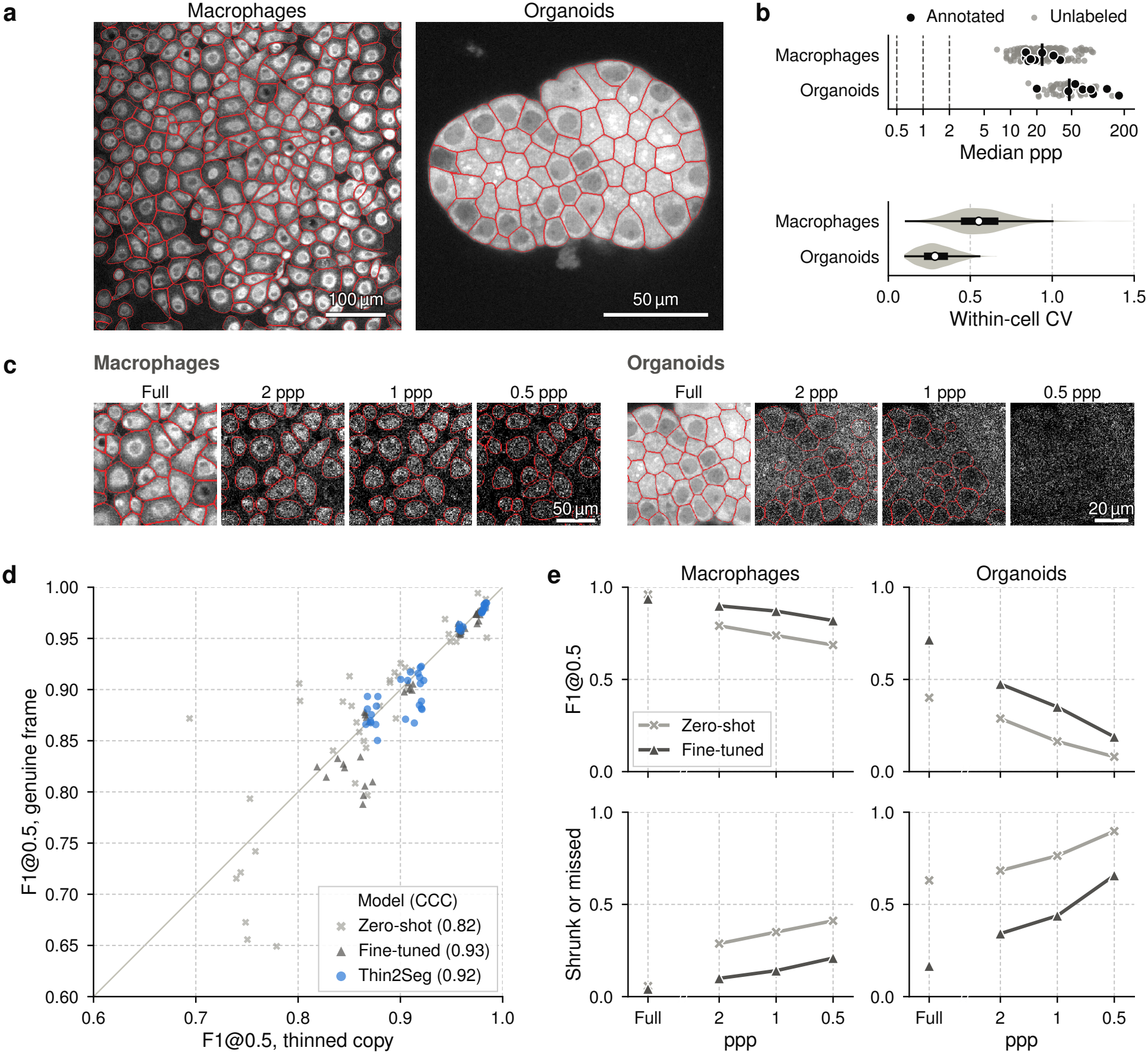
Effect of photon count on cell segmentation. **(a)** Full-photon FLIM images of macrophages and intestinal organoids. Red outlines indicate the annotated cell boundaries. **(b)** Top: median ppp of every image in log scale, with the dataset median as a vertical bar. Dashed lines mark the budgets of 2, 1 and 0.5 ppp. Bottom: distribution of the within-cell coefficient of variation (CV) of per-pixel photon counts across annotated cells. **(c)** Examples of thinned images at 2, 1, and 0.5 ppp. Outlines obtained from zero-shot Cellpose-SAM show degradation at low photon counts. **(d)** F1@0.5 scores for individual recorded macrophage frames (vertical axis) versus full recordings thinned to match each frame’s photon count (horizontal axis). Each point represents one frame from an annotated image; scores for fine-tuned Cellpose-SAM and Thin2Seg are averaged across training splits. Legend values report Lin’s concordance correlation coefficient (CCC). **(e)** Zero-shot and fine-tuned Cellpose-SAM against photon budget.

Each macrophage recording consists of five frames, each frame spanning one fifth of the full acquisition time and providing 3-8 ppp in the annotated images. We compared segmentation scores on individual frames with those on copies of the full recording thinned to match each frame’s photon count. For every model (zero-shot, fine-tuned, Thin2Seg), mean F1@0.5 differed by at most 0.01 between the two conditions, with a concordance correlation coefficient of 0.82 for zero-shot, 0.93 for fine-tuned Cellpose-SAM and 0.92 for Thin2Seg (Fig. 2(d)).

We then evaluated segmentation at photon budgets of 2, 1, and 0.5 ppp. At 1 ppp, the thinned images retained 1.1-14% of the original photons in the macrophage dataset and 0.6-6.3% in the organoid dataset. At this budget, photon counts were sparse and cell boundaries were difficult to distinguish visually (Fig. 2(c)). In macrophage image sets, zero-shot Cellpose-SAM tended to capture the bright cell centers while missing the dimmer peripheral cytoplasm. At 0.5 ppp, 41% of annotated macrophages were classified as shrunk or missed, and mean F1@0.5 fell to 0.69. The decline was larger in organoid images, where mean F1@0.5 fell from 0.40 to 0.08 (Fig. 2(e)). Fine-tuning on the annotated full-photon image improved segmentation at reduced photon budgets on both datasets, although performance still declined as photon counts fell.

### 3.2 Thin2Seg outperforms denoise-then-segment pipelines

With a single annotated training image per split, Thin2Seg achieved the highest mean F1 scores on both datasets at 1 and 0.5 ppp (Fig. 3(a), Table 1). The gains were most evident in more accurate cell boundaries for macrophages and improved cell detection in organoid images. On macrophages, it reached an F1@0.5 score of 0.91 at 1 ppp and 0.88 at 0.5 ppp, against 0.88 and 0.84 for photon augmentation. The lead was larger at F1@0.75, with 0.71 and 0.64 against 0.65 and 0.56 at 1 and 0.5 ppp. For organoids, it reached an F1@0.5 score of 0.60 and 0.47, against 0.45 and 0.35 from photon augmentation. Thin2Seg also recovered 59% of the annotated cells at 1 ppp, against 43% for photon augmentation. Paired comparisons showed that Thin2Seg scored significantly higher than photon augmentation on both datasets at 1 and 0.5 ppp and at both IoU thresholds (all *p ≤* 0.016, Supplementary Table S3). When applied to the organoid dataset, Thin2Seg was also scored higher at full photon counts, with an F1@0.5 of 0.81 against 0.71 for photon augmentation (*p* = 0.008).

**Fig 3.**
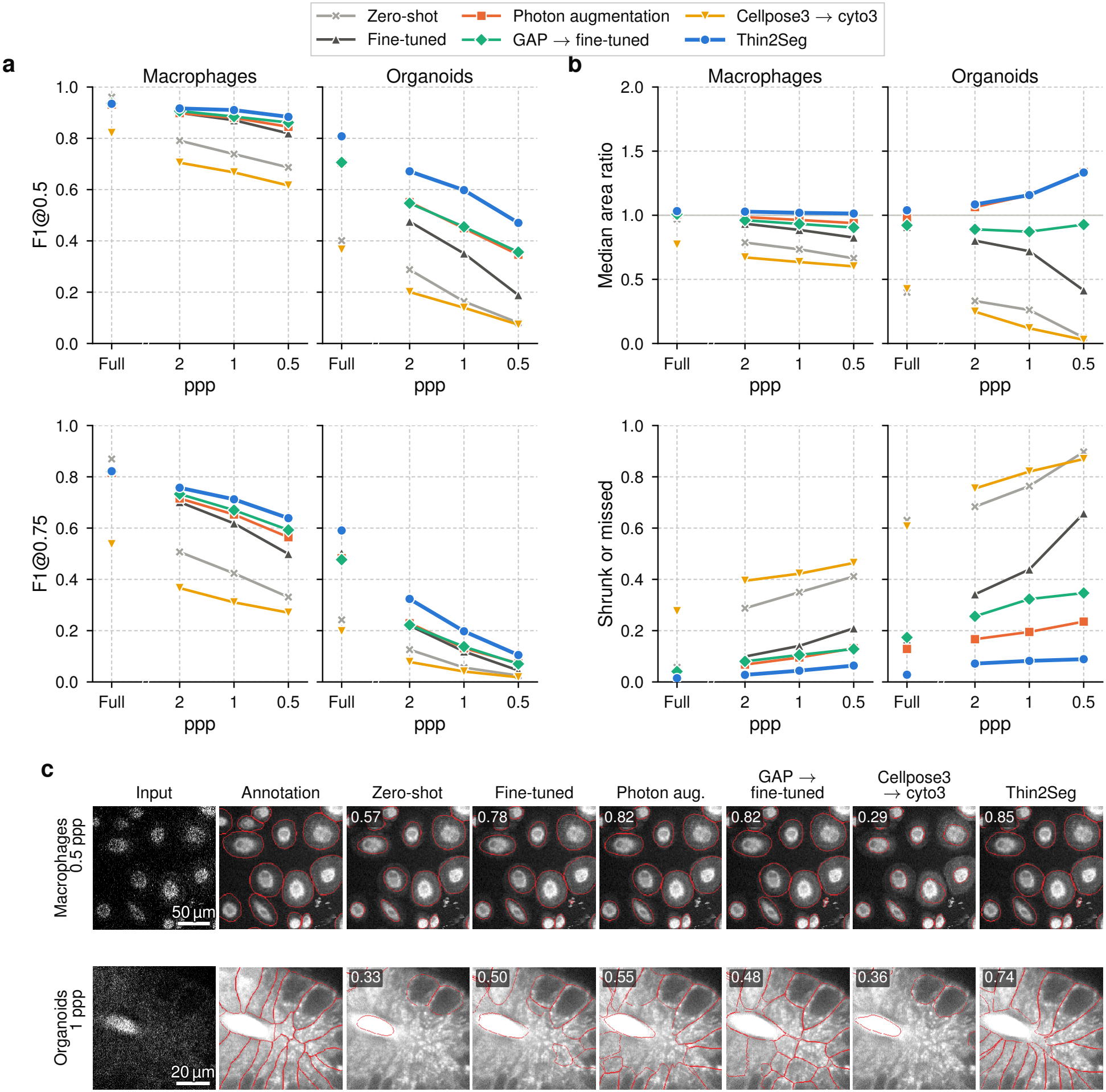
Comparison with other methods. **(a)** F1@0.5 and F1@0.75 scores. **(b)** Median ratio of predicted to annotated cell area (top) and proportion of annotated cells classified as shrunk or missed (bottom). **(c)** Example crops from macrophage and organoid images segmented at 0.5 and 1 ppp, respectively. Red outlines show predicted cell boundaries. The displayed F1@0.5 scores are computed on the uncropped images at the indicated photon budget.

**Table 1.** Cell segmentation performance across photon budgets. Each entry reports F1@0.5 / F1@0.75, with masks generated at the default pixel-level logit threshold (*λ* = 0). At each reduced photon budget, scores for each image are first averaged over three independent thinning draws shared by all methods. The two rows for each method show the mean and standard deviation across the held-out image evaluations from all eight splits (seven test images per split). The underlined scores are for zero-shot Cellpose-SAM on full-photon macrophage images. Its predictions informed <u>the annotations, which may have inflated those scores.</u>

|  | Macrophages |  |  | Organoids |  |  |
| Method | Full | 1 ppp | 0.5 ppp | Full | 1 ppp | 0.5 ppp |
|---|---|---|---|---|---|---|
| Cellpose-SAM (zero) | 0.96 / 0.87 | 0.74 / 0.42 | 0.69 / 0.33 | 0.40 / 0.24 | 0.16 / 0.06 | 0.08 / 0.02 |
|  | 0.04 / 0.16 | 0.11 / 0.18 | 0.12 / 0.13 | 0.32 / 0.29 | 0.17 / 0.08 | 0.13 / 0.06 |
| Cellpose-SAM (fine) | **0.94** / **0.83** | 0.87 / 0.62 | 0.82 / 0.50 | 0.72 / 0.50 | 0.35 / 0.12 | 0.19 / 0.04 |
|  | 0.04 / 0.08 | 0.10 / 0.14 | 0.13 / 0.16 | 0.27 / 0.29 | 0.27 / 0.12 | 0.19 / 0.07 |
| Photon augmentation | 0.93 / 0.81 | 0.88 / 0.65 | 0.84 / 0.56 | 0.71 / 0.48 | 0.45 / 0.13 | 0.35 / 0.07 |
|  | 0.05 / 0.09 | 0.09 / 0.14 | 0.11 / 0.15 | 0.23 / 0.29 | 0.22 / 0.12 | 0.21 / 0.08 |
| GAP (zero) | 0.91 / 0.68 | 0.79 / 0.44 | 0.75 / 0.37 | 0.35 / 0.20 | 0.18 / 0.05 | 0.11 / 0.03 |
|  | 0.05 / 0.16 | 0.11 / 0.13 | 0.11 / 0.12 | 0.33 / 0.28 | 0.16 / 0.07 | 0.14 / 0.06 |
| GAP (fine) | **0.94** / 0.82 | 0.88 / 0.67 | 0.86 / 0.59 | 0.71 / 0.48 | 0.45 / 0.14 | 0.36 / 0.07 |
|  | 0.05 / 0.09 | 0.08 / 0.12 | 0.09 / 0.12 | 0.28 / 0.28 | 0.24 / 0.11 | 0.21 / 0.06 |
| Cellpose3 (fine) | 0.93 / 0.82 | 0.87 / 0.64 | 0.82 / 0.53 | 0.66 / 0.44 | 0.32 / 0.09 | 0.18 / 0.03 |
|  | 0.06 / 0.10 | 0.09 / 0.14 | 0.12 / 0.16 | 0.25 / 0.27 | 0.20 / 0.08 | 0.15 / 0.04 |
| Cellpose3 (cyto3) | 0.82 / 0.54 | 0.67 / 0.31 | 0.62 / 0.27 | 0.37 / 0.20 | 0.14 / 0.04 | 0.07 / 0.02 |
|  | 0.12 / 0.14 | 0.19 / 0.15 | 0.23 / 0.14 | 0.30 / 0.26 | 0.17 / 0.05 | 0.10 / 0.02 |
| Thin2Seg | 0.93 / 0.82 | **0.91** / **0.71** | **0.88** / **0.64** | **0.81** / **0.59** | **0.60** / **0.20** | **0.47** / **0.10** |
|  | 0.04 / 0.10 | 0.06 / 0.13 | 0.07 / 0.14 | 0.14 / 0.25 | 0.15 / 0.13 | 0.17 / 0.09 |

GAP restoration followed by fine-tuned Cellpose-SAM yielded lower mean F1 scores than Thin2Seg on both datasets. Using GAP trained on unlabeled images from each dataset, this baseline achieved mean F1@0.5 scores of 0.88 and 0.86 on macrophages, and 0.45 and 0.36 for organoids, at 1 and 0.5 ppp respectively. In paired per-image comparisons, Thin2Seg significantly outperformed the GAP baseline on organoids across both IoU thresholds at 1 ppp (*p* = 0.016), and at 0.5 ppp achieved significantly higher F1@0.75 (*p* = 0.039) while improving F1@0.5 on six of the eight images (*p* = 0.055). On macrophages, Thin2Seg exceeded the GAP baseline by 0.02–0.05 at both budgets and IoU thresholds, with higher scores on six or seven of the eight images, though these gains did not reach statistical significance (0.055 *≤ p ≤* 0.078, Supplementary Table S3).

Cellpose3 restoration followed by fine-tuned Cellpose-SAM achieved lower mean F1@0.5 scores than Thin2Seg at both photon budgets. At 1 and 0.5 ppp, the scores were 0.87 and 0.82 for macrophages and 0.32 and 0.18 for organoids, respectively. Segmenting the restored images with the built-in `cyto3` model yielded lower scores still (Fig. 3(a)).

Applying to macrophages, Thin2Seg’s advantage over the restoration baselines was larger at the stricter IoU threshold of 0.75, consistent with better preservation of cell area. At 1 ppp, 11% of annotated macrophages were classified as shrunk or missed after GAP restoration and segmentation with fine-tuned Cellpose-SAM, compared with 4% for Thin2Seg. The corresponding median area ratios were 0.93 and 1.02 (Fig. 3(b)).

### 3.3 Thin2Seg reduces segmentation error

We assessed segmentation errors by comparing cell matches at full photon counts (model error) and after thinning (photon-induced error, Fig. 4).

**Fig 4.**
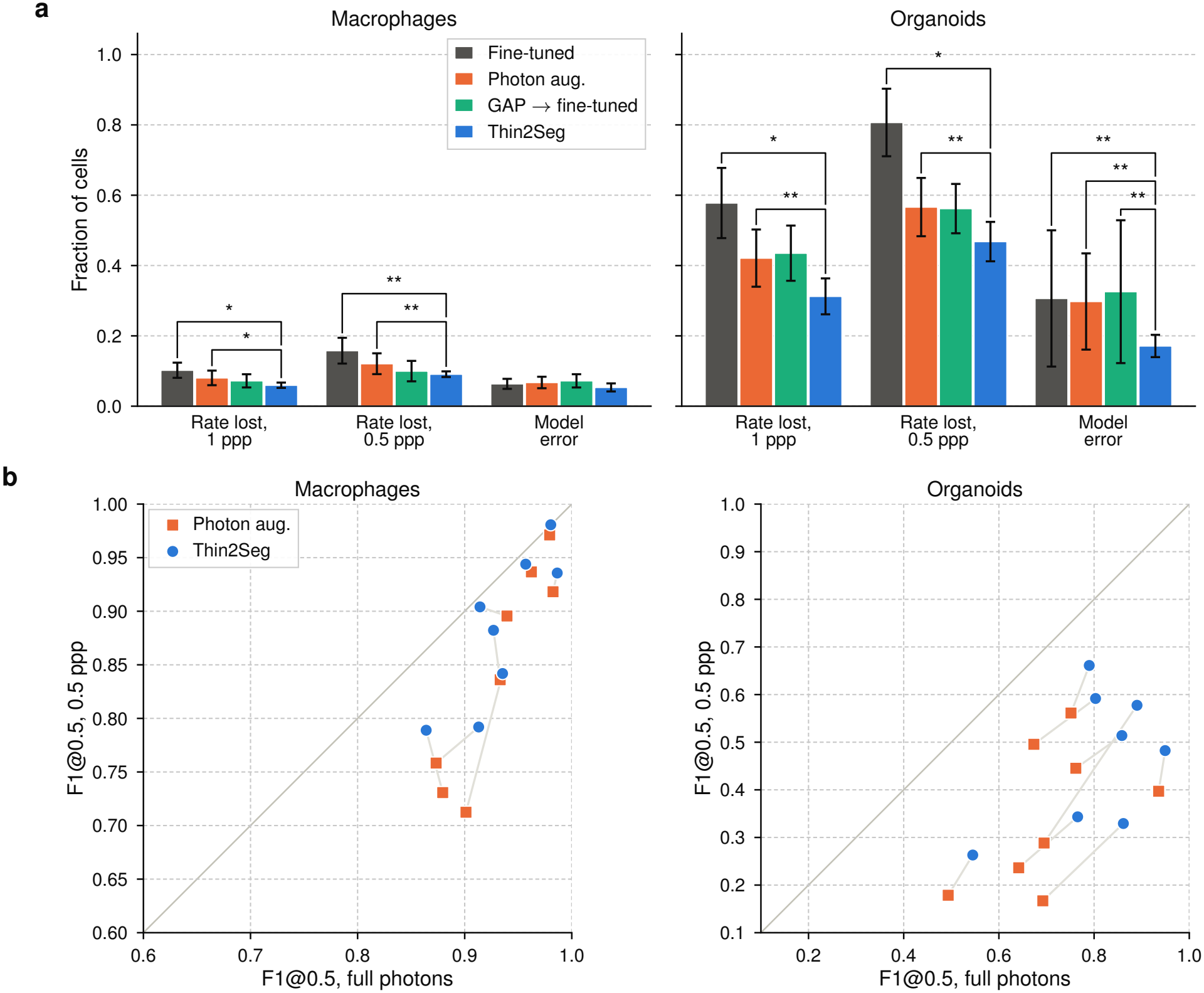
Model error and photon-induced error. **(a)** Model error at full photon counts and rate lost at 1 and 0.5 ppp for macrophages and organoids (IoU threshold 0.5). Bars show means and error bars show standard deviations. Asterisks mark comparisons with Thin2Seg in two-sided Wilcoxon signed-rank tests on eight paired images per dataset (*∗* for *p <* 0.05 and *∗∗* for *p <* 0.01). **(b)** Per-image F1@0.5 scores for Thin2Seg and photon augmentation at full photon counts (horizontal axis) and at 0.5 ppp (vertical axis). Scores are averaged over the splits in which each image was held out. gray lines connect the two methods’ points for each image.

Applied to macrophages, full-photon model error ranged from 5% to 7% across the four methods. Among cells matched at full photon counts, Thin2Seg lost 6% at 1 ppp and 9% at 0.5 ppp. The corresponding rates were 10% and 16% for fine-tuned Cellpose-SAM, 8% and 12% for photon augmentation, and 7% and 10% for GAP followed by fine-tuned Cellpose-SAM. Thin2Seg lost significantly fewer cells than fine-tuned Cellpose-SAM (*p ≤* 0.016) and photon augmentation (*p ≤* 0.039) at both budgets. GAP lost slightly more cells than Thin2Seg on average, but the differences were not significant (*p ≥* 0.46, Supplementary Table S4). A mask that shrinks around the bright center of a macrophage can still meet the IoU threshold of 0.5. The fraction of shrunk or missed cells and the stricter F1@0.75 metric make these changes more apparent (Fig. 3(b), Table 1).

Applied to organoids, Thin2Seg had lower full-photon model error (17%) than every baseline (30-33%) across all eight images (*p* = 0.008). When thinned to 1 ppp, it also retained 69% of its full-photon matched cells, significantly exceeding photon augmentation (58%, *p* = 0.008) and fine-tuned Cellpose-SAM (42%, *p* = 0.039), and outperforming GAP denoising (56%) on seven of the eight images (*p* = 0.055, Supplementary Table S4).

Figure 4(b) compares per-image F1@0.5 scores at full photon counts and at 0.5 ppp. On macrophages, Thin2Seg and photon augmentation had similar full-photon scores on average, and Thin2Seg’s scores declined less after thinning. On organoids, Thin2Seg’s advantage at full photon counts persisted after thinning. At 0.5 ppp, Thin2Seg scored higher on all eight images in each dataset, with gains of up to 0.13 on macrophages.

### 3.4 Training variants

Here we compare Thin2Seg with its three variants (Sec. 2.4). Table 2 shows that replacing the EMA teacher with a frozen, fine-tuned teacher changed the mean F1 scores on macrophages by at most 0.01 across both photon budgets and IoU thresholds (Supplementary Table S4). On organoids, the mean F1@0.5 score at 1 ppp fell from 0.60 with the EMA teacher to 0.56 with the frozen teacher. Thin2Seg scored higher on six of the eight organoid images (*p* = 0.055, Supplementary Table S4). The frozen-teacher variant also had a higher full-photon model error on all eight organoid images (27% vs. 17%, *p* = 0.008). At full photon counts, the fine-tuned model that supplied the frozen targets performed similarly to Thin2Seg on macrophages and scored lower on organoids (Table 1). This pattern suggests that the frozen-teacher variant may depend on how well its teacher generalizes from the single annotated training image. The EMA teacher derives its targets from a moving average of the student’s weights and requires no separate teacher training.

**Table 2.**
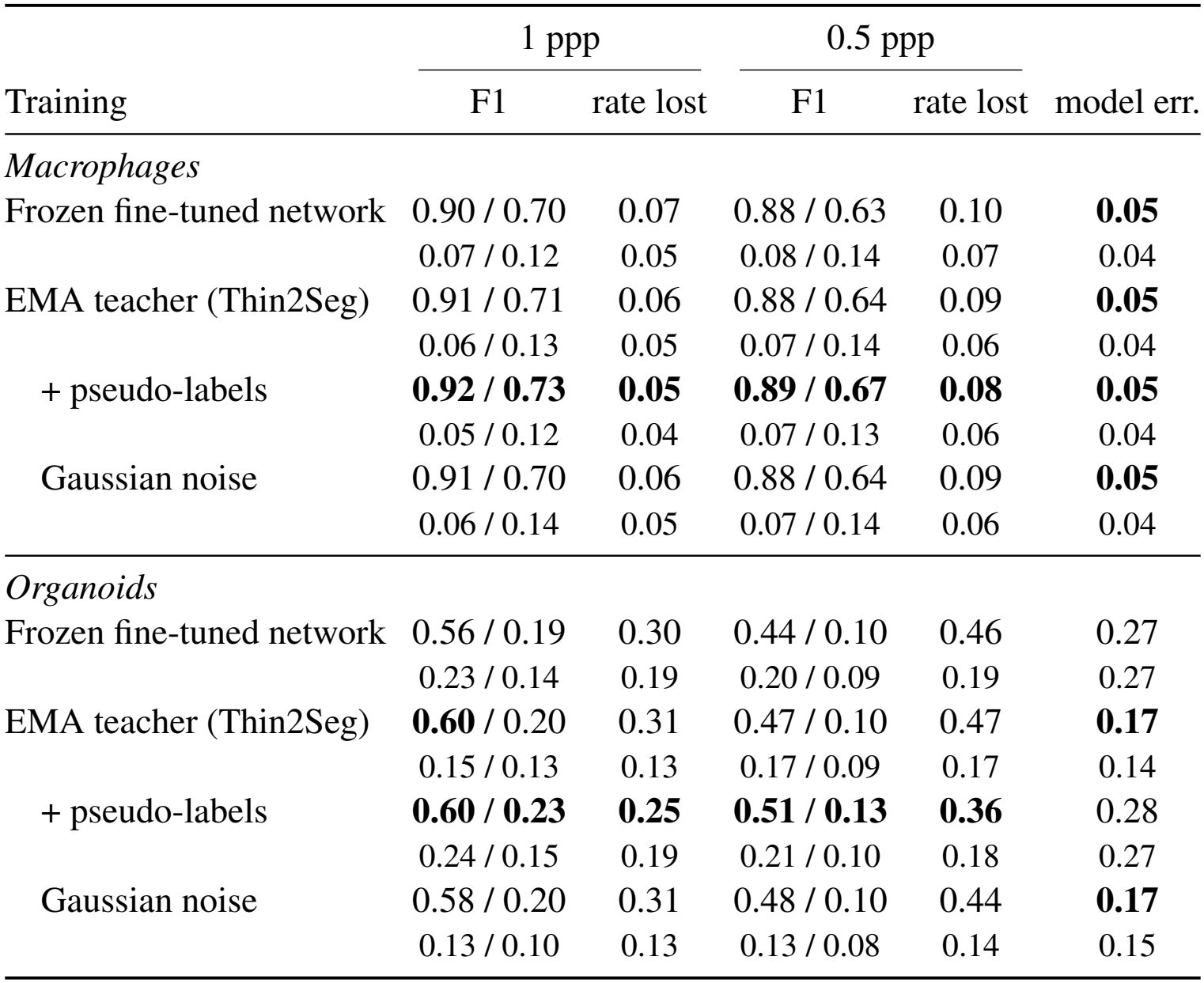
Comparison with Thin2Seg variants. At each photon budget, F1 entries report F1@0.5 and F1@0.75. Rate lost is reported at each budget, and model error is reported at full photon counts. Both error metrics use an IoU threshold of 0.5. Masks are generated at the default cell-probability logit threshold (*λ* = 0). For each variant, the first row gives the mean and the second gives the standard deviation across eight splits with seven held-out images per split. At reduced photon budgets, scores are averaged over thinning draws for each image before these statistics are computed. Supplementary Table S2 reports results with thresholds tuned separately for each image.

Regarding macrophages, the pseudo-label variant improved mean F1 scores by 0.01-0.03 across both photon budgets and IoU thresholds. On organoids, mean F1@0.5 was similar at 1 ppp (0.60 for both) and increased from 0.47 to 0.51 at 0.5 ppp. The rate lost decreased at both budgets, while full-photon model error rose from 17% to 28%. Supplementary Fig. S1 illustrates how segmentation errors from the labeling network carried over to the pseudo-label variant in one training split. The results suggest that the benefit of pseudo-labels depends on how well the labeling network generalizes from the single annotated training image.

To assess the effect of the training noise model, we replaced binomial thinning with a Gaussian approximation (Sec. 2.4). At 1 and 0.5 ppp, the mean F1 scores of the Gaussian variant differed from Thin2Seg by less than 0.02 on both datasets, and no comparison was significant (*p ≥* 0.078, Supplementary Table S4). At full photon counts, the Gaussian variant scored slightly higher on organoids on average (mean F1@0.5 of 0.82 versus 0.81). The Gaussian variant retained much of Thin2Seg’s performance, suggesting that full-photon feature matching can remain effective with an approximate noise model.

### 3.5 Label-free certification of low-photon masks

Cellpose’s built-in flow-error check often accepts low-photon masks that disagree with the corresponding full-photon predictions. In particular, Cellpose’s flow-error check accepted over 99% of macrophage masks at every photon budget. Among accepted masks, the proportion that failed to meet the required overlap with the full-photon predictions rose from 6-7% at 4 ppp to 21-28% at 0.5 ppp for macrophages. For organoids, this proportion reached 37-48% at 0.5 ppp (Fig. 5(b)).

**Fig 5.**
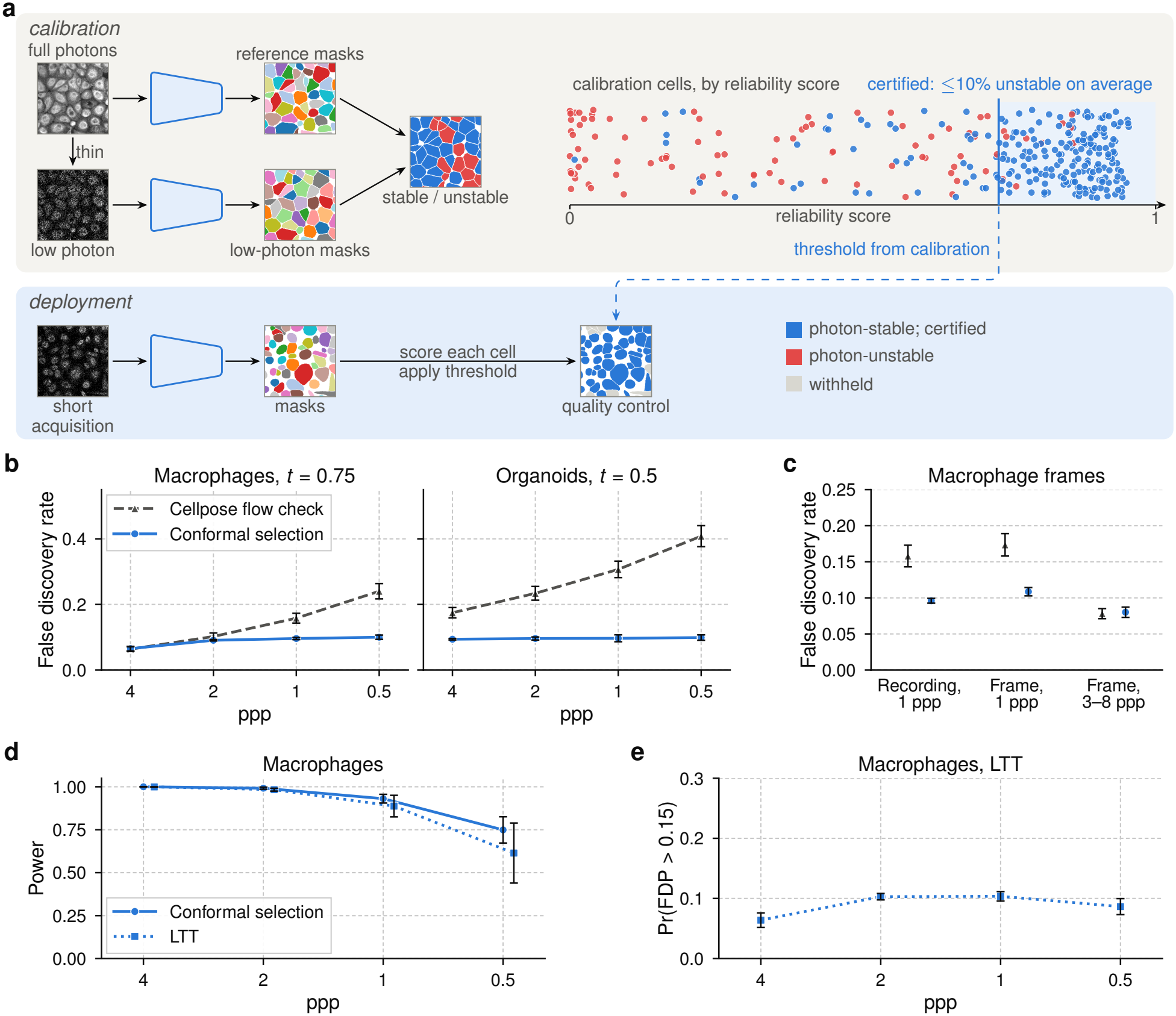
Label-free certification for low-photon cell masks. **(a)** Held-out unlabeled acquisitions are segmented at full photons and after thinning. A predicted cell is considered photon-stable if its mask has IoU at least *t* with the full-photon mask (*t* = 0.75 for macrophages, 0.5 for organoids). Conformal selection sets a threshold on a per-cell reliability score such that the expected fraction of unstable cells among those certified is at most the target false discovery rate (FDR), *α* = 0.1. **(b)** FDR of Thin2Seg masks using conformal selection compared against flow-error checking, over different photon budgets. The FDR increases at lower photon budget when only checking for flow-error (threshold 0.8). **(c)** Empirical FDR of the flow-error check and conformal selection on macrophage images under three conditions: full recordings thinned to 1 ppp, individual frames thinned to 1 ppp, and unthinned individual frames (3-8 ppp). **(d)** Power, the fraction of stable cells certified, on macrophages for conformal selection and LTT across photon budgets. **(e)** Fraction of held-out macrophage acquisitions in which more than 15% of the masks certified by LTT are unstable. Points show means over training splits and error bars show standard deviations.

Conformal selection kept the error rate among certified masks at the 10% target (Sec. 2.6). At 1 and 0.5 ppp, Thin2Seg’s empirical FDR ranged from 8% to 12% across the two datasets, compared with 14% to 48% for Cellpose’s flow-error check. For macrophages, calibration on thinned images also transferred to recorded single frames, with FDRs of 8–11% against up to 17% for the flow check (Fig. 5(c)). The highest, 11% on frames thinned to 1 ppp, is due to the small photon distribution differences between thinned and recorded frames. The power, or the fraction of stable masks certified, decreased with the photon budget (Fig. 5(d)). At 1 and 0.5 ppp, conformal selection certified 93% and 75% of the stable macrophage masks, and 44% and 27% of the stable organoid masks.

While conformal selection controls the average error rate over all masks, LTT bounds this per acquisition (Sec. 2.6). On macrophages, 10% of held-out acquisitions at 1 ppp and 9% at 0.5 ppp had an FDP above 15%, well within the 20% target (Fig. 5(e)). For each training split and photon budget, more than 20% of acquisitions exceeded this limit in at most 11% of the 200 evaluation splits, close to the 10% allowance at 90% confidence (Supplementary Table S6). However, this per-acquisition guarantee costs power: LTT certified 89% and 61% of the stable masks at 1 and 0.5 ppp, against 93% and 75% with conformal selection (Fig. 5(d)). LTT was not applied to organoids, because the dataset is too small for the binomial test to select a threshold at a sufficiently high confidence.

Certification tests stability, not full-photon model correctness. Because certification measures agreement with the full-photon prediction, errors shared by both masks can pass the check and require an independent reference, such as manual annotations, to identify (Sec. 4).

### 3.6 Application: segmentation-guided lifetime estimation

We estimated fluorescence lifetimes in photon-thinned FLIM images by pooling photons within each predicted cell mask and fitting the pooled decay histogram. For each annotated cell, the reference lifetime was obtained by fitting the full-photon histogram within its annotated mask (Fig. 6(a)).

**Fig 6.**
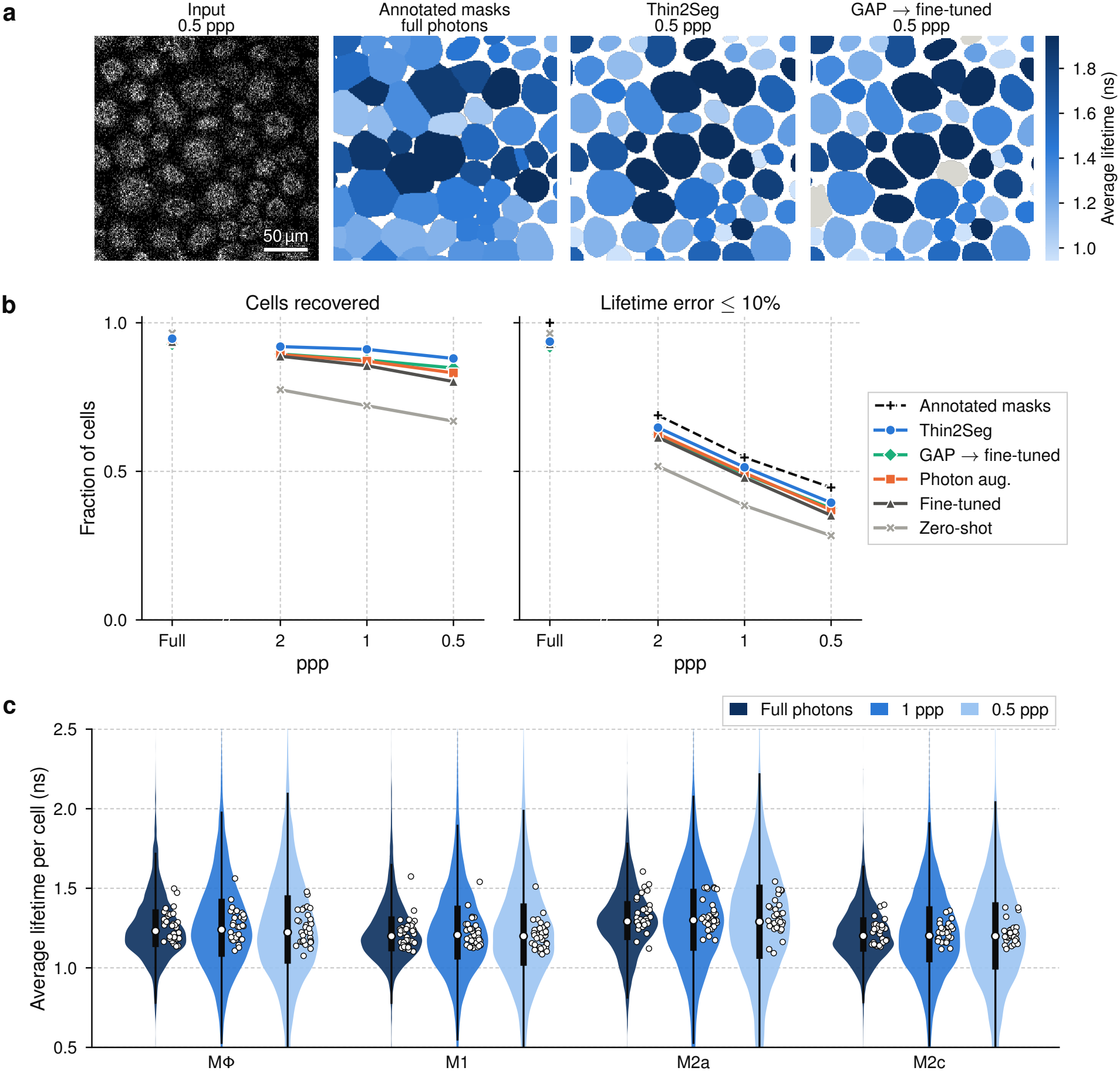
Segmentation-guided fluorescence lifetime estimation at low photon counts. **(a)** Per-cell lifetime estimates for an example macrophage image crop. Reference lifetimes were fitted from full-photon data pooled within the annotated masks. For Thin2Seg and GAP followed by fine-tuned Cellpose-SAM, lifetimes were fitted from photons pooled within the predicted masks at 0.5 ppp. gray indicates annotated cells that were unmatched at an IoU threshold of 0.5. **(b)** Fraction of annotated cells recovered (left) and fraction recovered with a lifetime estimate within 10% of the full-photon reference (right). Both fractions are calculated over all annotated cells. The dashed line shows the proportion within 10% when photons are pooled within the annotated masks at each photon budget. **(c)** Distributions of amplitude-weighted mean lifetimes *τ*_amp_ for cells segmented by Thin2Seg, grouped by polarization state and photon budget. Each white dot shows the median cell lifetime for one image.

At 1 and 0.5 ppp, Thin2Seg recovered 91% and 88% of annotated cells, respectively. Recovery rates were 87% and 85% for GAP followed by fine-tuned Cellpose-SAM and 87% and 83% for photon augmentation. Moreover, at these two budgets, Thin2Seg masks yielded lifetime estimates within 10% of full-photon reference values for 51% and 39% of all annotated cells. These proportions were close to those obtained by pooling photons within the annotated masks at the corresponding budgets (Fig. 6(b)).

Across 133 held-out recordings segmented by Thin2Seg, the median lifetime for each polarization state varied by at most 0.02 ns across photon budgets. Within each state, the interquartile range of single-cell lifetimes widened from 0.22-0.25 ns at full photon counts to 0.39-0.47 ns at 0.5 ppp, consistent with increased photon noise (Fig. 6(c)). Image-level Kruskal-Wallis tests detected differences among the four polarization states at full photon counts and at 1 and 0.5 ppp (*H* = 32.0, 31.1, and 28.9, respectively, with all *p <* 10*^−^*^5^). Holm-adjusted pairwise Dunn tests found that M2a macrophages differed from each of the other three states at every budget (Supplementary Table S5). The median absolute percentage difference between each image’s median cell lifetime and its full-photon value was 1.4% at 1 ppp and 2.3% at 0.5 ppp. At these budgets, 95% and 89% of images, respectively, met the 5% agreement criterion described by Samimi et al.^11^

On organoids, we evaluated pooling at 2 and 1 ppp, because at 0.5 ppp every method recovered fewer than half of the annotated cells. At 2 and 1 ppp, Thin2Seg masks yielded lifetime estimates within 10% of the full-photon reference for 55% and 39% of annotated cells, compared with 44% and 30% for photon augmentation and 40% and 27% for GAP followed by fine-tuned Cellpose-SAM (Supplementary Fig. S2). Thin2Seg’s lead came from more cells recovered, as the median lifetime error was similar among recovered cells for all three methods.

## 4 Discussion

Single-cell analysis requires accurate and unbiased delineation of individual cells. Pretrained models such as Cellpose-SAM^18^ enable automation of this step across a range of microscopy images. However, FLIM and other photon-counting modalities differ from conventional biological images. In label-free FLIM, low photon counts can obscure cell boundaries. Moreover, large files, vendor-specific formats, and differences in imaging protocols make it difficult to harmonize FLIM datasets across laboratories and pool enough data to train a dedicated foundation model. Thin2Seg helps to bridge this gap by allowing individual laboratories to adapt a pretrained segmentation model to their own low-photon FLIM images. Training requires one annotated image and a set of unlabeled full-photon images. In our experiments, training took about 30 minutes on a single GPU with 12 GB of memory. At inference, the adapted network segments low-photon images directly.

As photon counts fell, the baseline methods often captured only part of a cell or missed it altogether. Cellpose-SAM remained sensitive to photon loss after fine-tuning on full-photon images. GAP restoration improved segmentation relative to fine-tuning alone, but smoothed intensity differences between adjacent cells in organoid images. Photon augmentation performed about as well as GAP followed by fine-tuned Cellpose-SAM, but its training examples came from only the annotated image, limiting the range of cell shapes and arrangements the model encountered. Thin2Seg learns features for segmentation directly from thinned inputs by training the student to predict features extracted from the corresponding full-photon images. This feature-matching objective allows the unlabeled recordings to contribute to training. On organoids, Thin2Seg also achieved higher F1 scores at full photon counts, suggesting that the additional unlabeled images may help the model generalize beyond the single annotated training image.

Thin2Seg’s gains were most evident in the extent of macrophage masks and in the detection of organoid cells. This difference may reflect how photon counts vary across pixels within a cell. Macrophages have bright central regions and dimmer peripheral cytoplasm. As photon counts fall, the cell periphery becomes harder to distinguish, and baseline masks tend to shrink toward the center. Thin2Seg better preserved the extent of these cells. In organoids, the cytoplasm is more evenly fluorescent, and the boundaries between tightly packed cells become difficult to distinguish at low photon counts. Here, Thin2Seg’s main advantage was that it detected more cells. Precise delineation of organoid cells remained difficult. Thin2Seg achieved the highest mean F1@0.75 among the tested methods, but its scores were 0.20 at 1 ppp and 0.10 at 0.5 ppp. Applications that require precise boundaries in densely packed organoids may therefore need higher photon budgets.

Unlabeled full-photon recordings serve two purposes. They provide feature targets for learning from low-photon inputs and a reference for checking whether predicted masks remain stable after thinning. With this reference, conformal selection held the fraction of unstable masks among certified masks near 10%, and LTT can bound it within each acquisition at some cost in power. The former is suitable for readouts pooled across acquisitions, and the latter for readouts reported per acquisition. Nevertheless, model errors shared by both low- and full-photon predictions may still pass this stability check. Manual annotations provide an independent reference for measuring such errors. With one annotated training image per split, Thin2Seg left 5% of annotated macrophages and 17% of annotated organoid cells unmatched at full photon counts. Pseudo-labels from the labeling network provide additional mask supervision, and their value depends on how well the labeling network generalizes. On organoids, full-photon model error increased from 17% with Thin2Seg to 28% with the pseudo-label variant. Supplementary Fig. S1 illustrates how segmentation errors from the labeling network carried over to the trained model. We therefore recommend adding pseudo-labels only when the labeling network has demonstrated reliable segmentation on images representative of the intended dataset.

In segmentation-guided photon pooling, cell recovery determines how many cells can be analyzed, and the number of photons pooled within each mask affects the precision of the fitted lifetime. At 1 and 0.5 ppp, respectively, Thin2Seg recovered 51% and 39% of all annotated cells with lifetime estimates within 10% of their full-photon reference values. Pooling the thinned data within the annotated masks yielded approximately 55% and 45%, respectively. This suggests that improving segmentation alone would yield modest gains in lifetime accuracy at these photon budgets. The appropriate photon budget depends on the biological question. At 1 ppp, 95% of images had median cell lifetimes within 5% of their full-photon values, and M2a remained distinguishable from the other three polarization states. The median lifetime of each polarization state varied by at most 0.02 ns across the tested budgets. These results support population-level comparisons at 1 ppp. At the single-cell level, the lifetime distributions broadened as photon counts fell, so measurement noise can inflate apparent cell-to-cell variation. Studies of cellular heterogeneity may therefore require higher photon budgets.

Thin2Seg may support shorter acquisitions for live-cell FLIM, with the potential to reduce phototoxicity and resolve faster cellular dynamics in time-lapse studies. In particular, it can complement advances in FLIM instrumentation, such as detectors with higher quantum efficiency and shorter dead times. Whereas hardware advances increase photon collected per unit time, Thin2Seg lowers the photon count required for segmentation, allowing the two to be combined for further acquisition speed-ups. Nevertheless, this study does not include datasets with cell motion or photobleaching changes, so Thin2Seg’s segmentation accuracy on these types of short recordings remains speculative. The current 2D mask representation also limits segmentation of cells that overlap in projection, because each pixel can belong to at most one cell. Lastly, photon thinning preserves the arrival-time bin of each retained photon, so the training pairs contain time-resolved data. Future work can test whether adding these sparse time-resolved counts to the model provides enough lifetime contrast to improve segmentation.

## 5 Conclusion

Shorter FLIM acquisitions can improve temporal resolution and reduce light exposure, but the resulting lower photon counts make cell boundaries harder to delineate and annotate. Photon thinning pairs each full-photon recording with a spatially aligned low-photon image, allowing Thin2Seg to learn from unlabeled recordings alongside a single annotated training image. At inference, Thin2Seg segments low-photon images directly and achieved higher mean F1 scores than photon augmentation and denoising followed by segmentation at 1 and 0.5 photons per cell pixel. The gains were most evident in more complete macrophage masks and improved detection of cells in organoids. The paired recordings also provide a reference for calibrating mask certification without additional manual annotations, reducing the observed proportion of unstable masks among those accepted compared with flow-error checking. In photon-thinned macrophage recordings, segmentation-guided photon pooling with Thin2Seg supported population-level lifetime comparisons at 1 photon per cell pixel. Learning from full-photon feature targets may also support other low-photon FLIM analyses in live-cell and time-lapse studies.

### 5.1 Disclosures

Claude (Anthropic) was used for code debugging, figure arrangement and spacing, language and grammar support.

The authors declare that there are no financial interests, commercial affiliations, or other potential conflicts of interest that could have influenced the objectivity of this research or the writing of this paper.

## Code, Data, and Materials Availability

Code availability: the code for training and evaluation is available at https://github.com/GuangchenW/Thin2Seg.

Data availability: Data used for training and evaluation is available at https://zenodo.org/records/25125596.

## Acknowledgments

This project has received funding from the European Union’s Horizon 2021 doctoral network program under the Marie Skłodowska-Curie grant agreement No.101073507.

## Biographies

**Guangchen Wang** received a B.Sc. degree in computer science from the University of Massachusetts Amherst, USA, in 2023. He is currently a Ph.D. student in statistics in the School of Computer Science and Statistics at Trinity College Dublin, and a member of the MSCA Doctoral Network flIMAGIN3D. His research interests include deep learning for biomedical image analysis, human-in-the-loop learning, and Bayesian experimental design.

**Matteo Nosè** is a Ph.D. student working in the Monaghan Lab (Trinity College Dublin) on Fluorescence Lifetime Imaging Microscopy and Brillouin microscopy to decipher the macrophage stiffness and metabolic adaptations to optimize the design of biomaterial implants and modulate immunity directed foreign body response.

**Hang Zhou** is a doctoral fellow in the Tissue Engineering and Biomaterials Group, Department of Human Structure and Repair, Ghent University, and a member of the MSCA Doctoral Network flIMAGIN3D. His research focuses on live imaging of metabolism in stem cell-derived intestinal organoids. By combining fluorescence lifetime imaging microscopy with fluorescent tracers and machine learning, his work aims to follow metabolic dynamics of specific cell populations in living organoids.

**Ruslan I. Dmitriev** is an Associate Professor at Ghent University and board member of Ghent Light Microscopy Core. He has a long-standing research interest in live multi-parameter FLIM of 3D tissue models. His team pioneered imaging oxygenation of neurospheres and metabolic imaging of the small intestinal organoids. His current research interests are in multi-photon FLIM, imaging-assisted organoid & tissue engineering, as well as visualization of physiologically relevant (bio)molecular gradients in the living 3D tissue models.

**Michael G. Monaghan** is a Professor of Biomedical Engineering at Trinity College Dublin. He earned his B.Eng in biomedical (Sep. 2003-May 2007) and Ph.D. in Biomedical Engineering (Oct. 2008-May 2013) from the National University of Ireland Galway. As a Marie Curie Fellow, he conducted postdoctoral research in Germany at the Fraunhofer Institute and University Clinic Tubingen. His work spans biomaterials, human valvulogenesis, embryonic stem cells, cardiomyocyte differentiation, and non-invasive optical characterization techniques such as Raman microspectroscopy, FLIM, multiphoton, and Brillouin microscopy.

**Mimi Zhang** joined Trinity College Dublin as an assistant professor in October 2017. She holds a B.Sc. in Statistics from the University of Science and Technology of China (Sep. 2007-Jul. 2011), and a Ph.D. in Industrial Engineering from City University of Hong Kong (Nov. 2011-Dec. 2014). Before joining TCD, she was a research associate at the University of Strathclyde and Imperial College London. Her main research areas are machine learning and operations research, including functional data analysis, cluster analysis, Bayesian optimization, and reliability & maintenance (engineering).

## Notes

### Competing Interest Statement

The authors have declared no competing interest.

### Summary of Updates

Updated label-free certification method for clarification; revised Guassian noise variant; added more evaluation results and updated tables and figures; revised figure 5 for clarity; added new supplmentary figure.

