## Supplementary Material for "Thin2Seg: single-cell segmentation of label-free FLIM at low photon counts"

#### Supplementary tables

**Table S1 Sensitivity of segmentation errors to the cell-probability logit threshold.** Model error at full photon counts and rate lost at 1 and 0.5 ppp, with an IoU threshold of 0.5 and averaged across eight training splits. The *Default* columns reproduce the settings in main-text Fig. 4(a), with $\lambda = 0$. For the *Optimized* columns, we select the logit threshold that maximizes F1@0.5 on each full-photon test image and apply it to that image's thinned copies.

| | Default | | Optimized | |
| --- | --- | --- | --- | --- |
| Pipeline | model err. | rate lost | model err. | rate lost |
| *Macrophages* | | | | |
| Fine-tuned | 0.06 | 0.10 / 0.16 | 0.05 | 0.10 / 0.15 |
| Photon augmentation | 0.07 | 0.08 / 0.12 | 0.05 | 0.08 / 0.12 |
| GAP → fine-tuned | 0.07 | 0.07 / 0.10 | 0.05 | 0.07 / 0.10 |
| Thin2Seg | 0.05 | 0.06 / 0.09 | 0.04 | 0.07 / 0.11 |
| *Organoids* | | | | |
| Fine-tuned | 0.31 | 0.58 / 0.81 | 0.29 | 0.58 / 0.79 |
| Photon augmentation | 0.30 | 0.42 / 0.57 | 0.27 | 0.44 / 0.59 |
| GAP → fine-tuned | 0.33 | 0.44 / 0.56 | 0.30 | 0.44 / 0.57 |
| Thin2Seg | 0.17 | 0.31 / 0.47 | 0.17 | 0.33 / 0.49 |

**Table S2 Training variants of Thin2Seg with image-specific logit thresholds.** F1 entries give F1@0.5 and F1@0.75. For each test image and IoU threshold, we select the cell-probability logit threshold that maximizes the corresponding F1 score on the full-photon image and apply it to all thinned copies of that image. Rate lost at each photon budget and model error at full photon counts are evaluated at IoU 0.5. The first row for each variant reports the mean and the second reports the standard deviation, following main-text Table 2. Because threshold selection requires test annotations, these results serve only to assess sensitivity to the choice of threshold. The reported mean F1 scores differ by at most 0.02 from the corresponding default-threshold scores.

| | 1 ppp | | 0.5 ppp | | |
|---|---|---|---|---|---|
| Training | F1 | rate lost | F1 | rate lost | model err. |
| *Macrophages* | | | | | |
| Frozen fine-tuned network | **0.91** / 0.72 | **0.07** | 0.88 / 0.64 | 0.11 | **0.04** |
| | 0.06 / 0.12 | 0.05 | 0.07 / 0.14 | 0.07 | 0.03 |
| EMA teacher (Thin2Seg) | **0.91** / 0.72 | **0.07** | 0.87 / 0.64 | 0.11 | **0.04** |
| | 0.07 / 0.12 | 0.06 | 0.08 / 0.13 | 0.08 | 0.03 |
| + pseudo-labels | **0.91** / **0.74** | **0.07** | **0.89** / **0.67** | **0.10** | **0.04** |
| | 0.06 / 0.11 | 0.05 | 0.07 / 0.13 | 0.06 | 0.03 |
| Gaussian noise | **0.91** / 0.72 | **0.07** | 0.88 / 0.65 | **0.10** | **0.04** |
| | 0.06 / 0.12 | 0.05 | 0.07 / 0.12 | 0.08 | 0.03 |
| *Organoids* | | | | | |
| Frozen fine-tuned network | 0.56 / 0.18 | 0.32 | 0.44 / 0.09 | 0.48 | 0.25 |
| | 0.21 / 0.13 | 0.22 | 0.20 / 0.08 | 0.21 | 0.25 |
| EMA teacher (Thin2Seg) | 0.59 / 0.19 | 0.33 | 0.46 / 0.10 | 0.49 | **0.17** |
| | 0.15 / 0.12 | 0.14 | 0.17 / 0.09 | 0.18 | 0.14 |
| + pseudo-labels | **0.61** / **0.22** | **0.27** | **0.52** / **0.13** | **0.38** | 0.25 |
| | 0.22 / 0.15 | 0.22 | 0.20 / 0.10 | 0.21 | 0.23 |
| Gaussian noise | 0.58 / 0.19 | 0.33 | 0.47 / 0.10 | 0.47 | **0.17** |
| | 0.13 / 0.11 | 0.13 | 0.13 / 0.08 | 0.15 | 0.15 |

**Table S3 Paired comparisons of Thin2Seg with the baselines in main-text Table 1.** Each entry gives the number of annotated test images, out of eight, on which Thin2Seg achieved a higher F1 score than the comparison method, followed by the unadjusted $p$-value from a two-sided exact Wilcoxon signed-rank test. Before testing, scores for each image are averaged across thinning draws where applicable and across the splits in which the image was held out. Bold indicates comparisons favoring Thin2Seg at $p < 0.05$.

| | Full | | 1 ppp | | 0.5 ppp | |
|---|---|---|---|---|---|---|
| Thin2Seg vs. | F1@0.5 | F1@0.75 | F1@0.5 | F1@0.75 | F1@0.5 | F1@0.75 |
| *Macrophages* | | | | | | |
| Cellpose-SAM (zero) | 2/ .383 | 2/ .383 | **8/ .008** | **8/ .008** | **8/ .008** | **8/ .008** |
| Cellpose-SAM (fine) | 3/ .547 | 4/ .641 | 7/ .109 | 6/ .078 | **7/ .039** | **6/ .039** |
| Photon augmentation | 4/ 1.000 | 5/ .742 | **8/ .008** | **7/ .016** | **8/ .008** | **7/ .016** |
| GAP (fine) | 3/ .844 | 4/ .742 | 7/ .078 | 6/ .078 | 7/ .055 | 6/ .055 |
| GAP (zero) | 4/ .461 | 4/ .312 | **8/ .008** | **8/ .008** | **7/ .016** | **7/ .016** |
| Cellpose3 (fine) | 5/ .461 | 4/ .641 | 7/ .055 | 6/ .055 | **7/ .016** | **6/ .039** |
| Cellpose3 (cyto3) | **8/ .008** | **7/ .016** | **8/ .008** | **7/ .016** | **8/ .008** | **7/ .016** |
| *Organoids* | | | | | | |
| Cellpose-SAM (zero) | **6/ .039** | **6/ .039** | **8/ .008** | **7/ .016** | **7/ .016** | **7/ .016** |
| Cellpose-SAM (fine) | **7/ .023** | 6/ .078 | **6/ .039** | 6/ .109 | **8/ .008** | **8/ .008** |
| Photon augmentation | **8/ .008** | **7/ .016** | **8/ .008** | **8/ .008** | **8/ .008** | **8/ .008** |
| GAP (fine) | **8/ .008** | 6/ .055 | **7/ .016** | **7/ .016** | 6/ .055 | **7/ .039** |
| GAP (zero) | **7/ .023** | **7/ .023** | **8/ .008** | **7/ .016** | **7/ .016** | **7/ .016** |
| Cellpose3 (fine) | **8/ .008** | **7/ .016** | **8/ .008** | **7/ .016** | **8/ .008** | **8/ .008** |
| Cellpose3 (cyto3) | **8/ .008** | **7/ .016** | **8/ .008** | **8/ .008** | **8/ .008** | **8/ .008** |

**Table S4 Paired comparisons for main-text Fig. 4(a) and Table 2.** Each entry gives the number of annotated test images, out of eight, on which Thin2Seg performed better, followed by the unadjusted $p$-value from a two-sided exact Wilcoxon signed-rank test. Better performance corresponds to a higher F1 score or a lower error. Rate lost is computed separately for each image before testing. Both error metrics are evaluated at an IoU threshold of 0.5 with the default cell-probability logit threshold ($\lambda = 0$). For each dataset, the first three rows compare Thin2Seg with the baselines in Fig. 4(a), and the last three compare it with the training variants in Table 2. Bold indicates a difference favoring Thin2Seg at $p < 0.05$, and † indicates a difference favoring the comparison method at $p < 0.05$.

| | F1@0.5 | | F1@0.75 | | Rate lost | | Model |
|---|---|---|---|---|---|---|---|
| Thin2Seg vs. | 1 ppp | 0.5 ppp | 1 ppp | 0.5 ppp | 1 ppp | 0.5 ppp | error |
| *Macrophages* | | | | | | | |
| Fine-tuned | 7/ .109 | **7/ .039** | 6/ .078 | **6/ .039** | **7/ .016** | **8/ .008** | 7/ .109 |
| Photon aug. | **8/ .008** | **8/ .008** | **7/ .016** | **7/ .016** | **7/ .039** | **8/ .008** | 6/ .195 |
| GAP → fine-tuned | 7/ .078 | 7/ .055 | 6/ .078 | 6/ .055 | 5/ .461 | 4/ .742 | 7/ .078 |
| Frozen fine-tuned network | 5/ .461 | 3/ .844 | 4/ .742 | 4/ .641 | 4/ .641 | 4/ 1.000 | 3/ .578 |
| Thin2Seg + pseudo-labels | 2/ .109 | 0/ .008† | 2/ .039† | 0/ .008† | 3/ .109 | 1/ .023† | 2/ .688 |
| Thin2Seg, Gaussian noise | 6/ .195 | 6/ .195 | 5/ .383 | 5/ .641 | 5/ .844 | 5/ .742 | 4/ .383 |
| *Organoids* | | | | | | | |
| Fine-tuned | **6/ .039** | **8/ .008** | 6/ .109 | **8/ .008** | **6/ .039** | **7/ .016** | **8/ .008** |
| Photon aug. | **8/ .008** | **8/ .008** | **8/ .008** | **8/ .008** | **8/ .008** | **8/ .008** | **8/ .008** |
| GAP → fine-tuned | **7/ .016** | 6/ .055 | **7/ .016** | **7/ .039** | 7/ .055 | 6/ .148 | **8/ .008** |
| Frozen fine-tuned network | 6/ .055 | 5/ .109 | 5/ .461 | 5/ .148 | 5/ .547 | 6/ .250 | **8/ .008** |
| Thin2Seg + pseudo-labels | 2/ .461 | 2/ .055 | 2/ .055 | 0/ .008† | 1/ .055 | 0/ .008† | **7/ .023** |
| Thin2Seg, Gaussian noise | 4/ .461 | 4/ .844 | 4/ 1.000 | 3/ .742 | 4/ .844 | 2/ .078 | 2/ .938 |

**Table S5 Fluorescence lifetime comparisons among macrophage polarization states (Fig. 6(c)).** The analysis includes 133 held-out recordings, with 32-36 per state. For each recording and training split, we compute the median amplitude-weighted lifetime $\tau_{\mathrm{amp}}$ across cells segmented by Thin2Seg, then average those medians across splits. At each photon budget, the Kruskal-Wallis test compares the four polarization states. Its statistic is $H$, and the effect size is $\eta_H^2 = (H - k + 1)/(n - k)$, where $k = 4$ is the number of states and $n = 133$ is the number of recordings. The pairwise columns report two-sided Dunn test $p$-values with Holm adjustment across the six comparisons at each budget. Bold indicates adjusted $p < 0.05$.

| | Kruskal-Wallis | | | Pairwise Dunn, Holm-adjusted $p$ | | | | | |
|---|---|---|---|---|---|---|---|---|---|
| Budget | $H$ | $\eta_H^2$ | $p$ | MΦ-M1 | MΦ-M2a | MΦ-M2c | M1-M2a | M1-M2c | M2a-M2c |
| Full | 32.0 | 0.23 | $5.2 \times 10^{-7}$ | .051 | **.024** | .188 | $<$**.001** | .506 | $<$**.001** |
| 1 ppp | 31.1 | 0.22 | $8.2 \times 10^{-7}$ | **.042** | **.042** | .134 | $<$**.001** | .569 | $<$**.001** |
| 0.5 ppp | 28.9 | 0.20 | $2.4 \times 10^{-6}$ | .154 | **.016** | .285 | $<$**.001** | .659 | $<$**.001** |

**Table S6 Acquisition-level evaluation of Learn-then-Test on macrophage recordings.** The reliability-score threshold is calibrated with a target that, with at least 90% confidence over the calibration data, a new acquisition has a false discovery proportion (FDP) above 0.15 with probability at most 0.20. *Exceed* is the fraction of test acquisitions with FDP>0.15, averaged over 200 random splits. *Splits* $> 0.2$ is the fraction of splits in which more than 20% of test acquisitions exceed that FDP limit. *FDR* is estimated by averaging the FDP across test acquisitions, assigning an FDP of zero when no masks are certified. *Power* is the fraction of photon-stable masks that are certified. Organoid results are omitted because nine calibration recordings per split are insufficient for the binomial test to identify a threshold at the specified confidence level.

| | 1 ppp | | | | 0.5 ppp | | | |
|---|---|---|---|---|---|---|---|---|
| Split | Exceed | Splits $> 0.2$ | FDR | Power | Exceed | Splits $> 0.2$ | FDR | Power |
| A | .10 | .05 | .07 | .74 | .08 | .01 | .05 | .24 |
| B | .11 | .08 | .08 | .92 | .11 | .08 | .08 | .75 |
| C | .10 | .09 | .08 | .90 | .09 | .02 | .08 | .72 |
| D | .10 | .07 | .07 | .90 | .08 | .02 | .08 | .71 |
| E | .11 | .11 | .08 | .89 | .09 | .05 | .07 | .63 |
| F | .09 | .07 | .08 | .93 | .10 | .04 | .08 | .73 |
| G | .11 | .08 | .08 | .92 | .07 | .01 | .06 | .48 |
| H | .10 | .04 | .08 | .90 | .07 | .04 | .08 | .66 |
| Mean | .10 | .07 | .08 | .89 | .09 | .03 | .07 | .61 |

### Supplementary figures

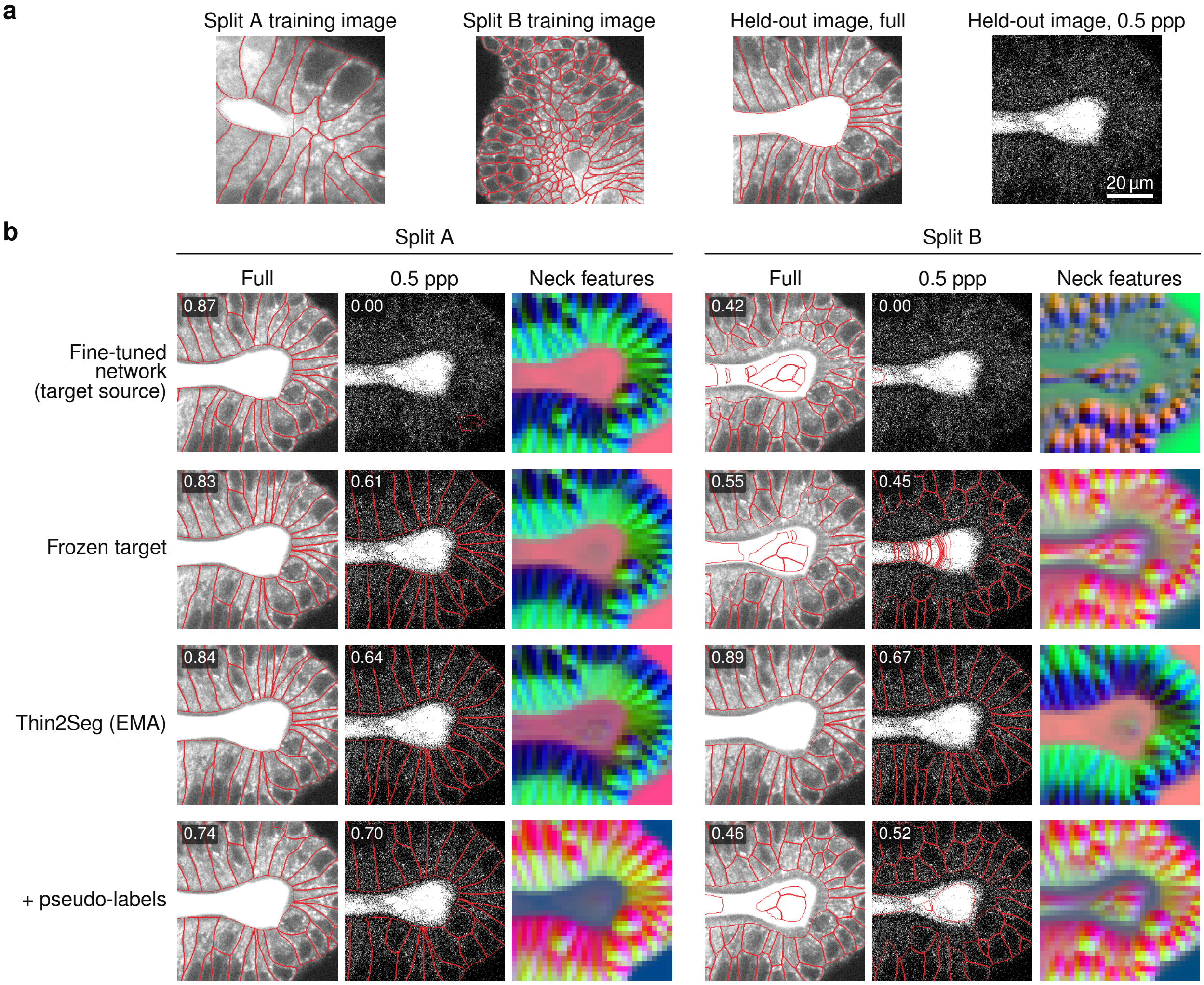


**Fig S1 Organoid segmentation and feature maps across two training splits.** **(a)** The annotated training image for each split (A and B) and the held-out image at full photon counts and 0.5 ppp. Red outlines indicate annotated cell boundaries. **(b)** From top to bottom, the rows show the fine-tuned network that supplies the frozen targets and pseudo-labels, the frozen-teacher variant, Thin2Seg with an EMA teacher, and Thin2Seg with pseudo-labels. For each split, the columns show predicted cell boundaries at full photon counts and 0.5 ppp, followed by the full-photon feature maps. Masks are generated at the default logit threshold ($\lambda = 0$). The displayed F1@0.5 scores are computed on the uncropped image. Feature maps are displayed in RGB from the first three principal components fitted separately for each panel, so colors represent a different projection in each panel. The displayed crops measure $256 \times 256$ pixels.

On split A, all four methods segment the image (F1 0.74-0.87). The Fine-tuned network achieved the highest performance at full photons, but failed to recover any cells at 0.5 ppp, whereas Thin2Seg (with an EMA teacher) ranked second at both budgets. On split B, the fine-tuned network over-segments the cells, and the two variants trained on its outputs propagate this error (F1 0.55 and 0.46). Thin2Seg avoided over-segmentation (F1 0.89) and maintained consistent feature representations.

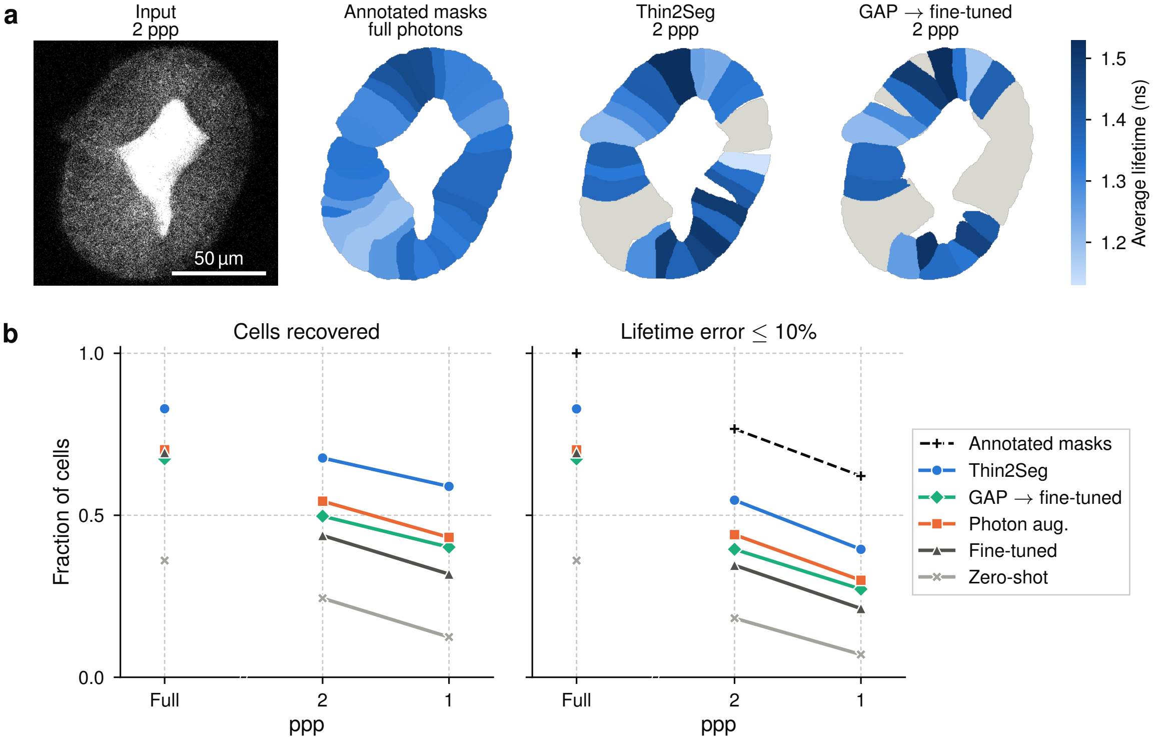


**Fig S2 Segmentation-guided lifetime estimation on organoids.** **(a)** Per-cell lifetime estimates for an organoid image. Reference lifetimes were fitted from full-photon data pooled within the annotated masks. Grey indicates annotated cells that were unmatched at an IoU threshold of 0.5. **(b)** Fraction of annotated cells recovered (left) and fraction recovered with a lifetime estimate within 10% of the full-photon reference (right), as in Fig. 6(b). Values are averaged over the eight training splits. Cell lifetimes vary little within an organoid image (interquartile range of the reference lifetimes is 0.05-0.15 ns), so these results describe segmentation and photon-count limits rather than biological variation.
